# Neutrophil-platelet clusters in endometriotic lesions and integrin-defined extracellular vesicle subpopulations in peritoneal fluid: a pilot study

**DOI:** 10.64898/2026.12.23.776339

**Authors:** Roberta Di Florio, Morena Pirotta, Tommaso D’Anna, Paola Gagni, Laura Sola, Beatrice Belmonte, Francesco Valle, Marco Brucale, Valeria Cancila, Simona Merighi, Serena Rustichelli, Giovanni Di Lorenzo, Federico Romano, Giuseppe Ricci, Stefania Biffi

**Affiliations:** University of Trieste, Trieste, Italy; Institute of Chemical and Technological Sciences "Giulio Natta", National Research Council of Italy, Milan, Italy; Department of Pharmaceutical Sciences, University of Milan, Milan, Italy; Department of Biomedicine and Prevention, University of Rome Tor Vergata, Rome, Italy; Tumor Immunology Unit, Department of Health Promotion, Mother and Child Care, Internal Medicine and Medical Specialties, University of Palermo, Palermo, Italy; Institute of Nanostructured Materials, Italian National Council of Research, Bologna, Italy; University School for Advanced Studies (IUSS), Pavia, Italy; Institute for Maternal and Child Health, IRCCS Burlo Garofolo, Trieste, Italy; Department of Medicine, Surgery and Health Sciences, University of Trieste, Trieste, Italy

**Keywords:** Extracellular vesicles, Endometriosis, Peritoneal fluid, Neutrophil–platelet crosstalk, Single-vesicle analysis, CD18, CD11b, CD41a

## Abstract

Extracellular vesicles (EVs) from peritoneal fluid and endometriotic lesions carry signatures of neutrophil and platelet activation, consistent with a role for neutrophil–platelet crosstalk in endometriosis-associated inflammation. Whether these cells engage through the MAC-1 integrin (CD11b/CD18) within lesions, and whether this interaction can be read out on single EVs, is unknown. We first analysed endometriotic biopsies by multiplex immunohistochemistry for CD11b, CD18 and the platelet marker CD61, and by immunofluorescence for PSGL-1 and P-selectin. CD11b+ and CD18+ neutrophils and CD61+ platelet elements clustered in the perivascular stroma, where PSGL-1+ leukocytes were apposed to P-selectin+ structures. We then profiled EVs from isolated and co-cultured neutrophils and platelets as a descriptive reference: CD41a capture preferentially retrieved platelet-derived EVs, and CD18+ particles on CD41a capture were scarce in platelet monocultures but increased with neutrophils. Finally, in an exploratory pilot (12 samples per group), we used Single-Particle Interferometric Reflectance Imaging Sensor (SP-IRIS) to profile CD11b, CD18 and CD41a co-expression on peritoneal fluid EVs from women with endometriosis and controls, with capture-resolved, sample-level analysis. The CD18 single-positive class on CD41a capture was higher in endometriosis (14.27% vs. 7.61%; nominal Welch p = 0.0376), whereas three CD11b-containing classes on CD63 capture were lower (nominal Welch p = 0.0356–0.0453). Collectively, these findings show that neutrophil–platelet clusters are present in endometriotic lesions, and that single-vesicle integrin profiling of peritoneal fluid reveals a hypothesis-generating, capture-dependent co-localization pattern compatible with neutrophil–platelet communication. This study also provides a reference workflow for integrin-based EV phenotyping; the pattern requires validation in larger cohorts.

**Graphical abstract:** 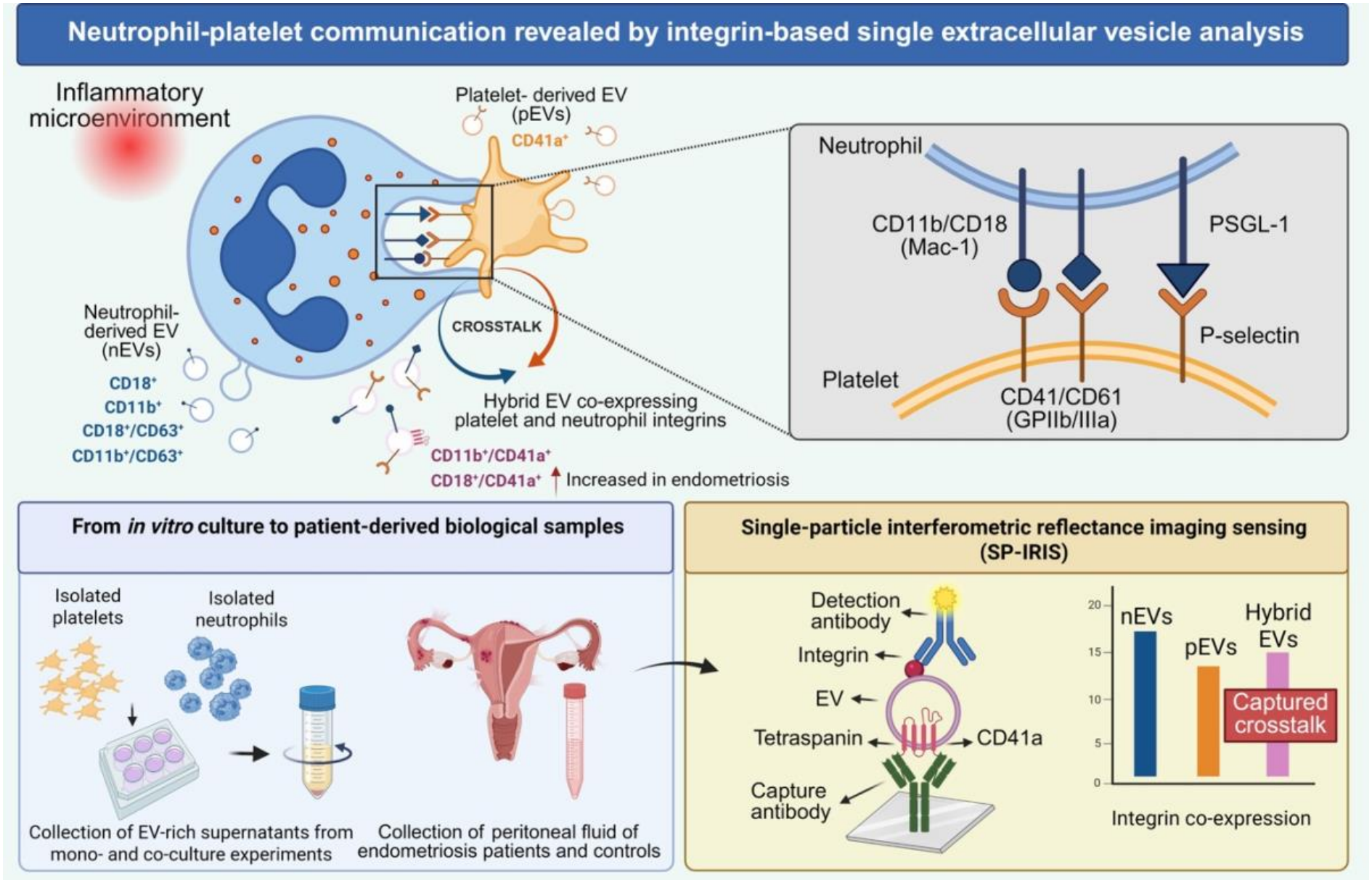

Neutrophils and platelets, clustered in endometriotic lesions, can communicate through extracellular vesicles (EVs) carrying integrins. Single-vesicle profiling by SP-IRIS of CD11b, CD18 and CD41a co-expression on peritoneal fluid EVs from women with endometriosis and controls, benchmarked against *in vitro* neutrophil–platelet co-cultures, reveals a capture-dependent integrin pattern compatible with neutrophil–platelet crosstalk, supporting integrin-based EV phenotyping as a tool to study inflammation in endometriosis.

## Introduction

Endometriosis is increasingly recognized as a systemic inflammatory disorder sustained by a profoundly altered microenvironment (1, 2). Defined by the growth of endometrial epithelium and stroma outside the uterine cavity, it elicits chronic inflammation that contributes to pelvic pain, dysmenorrhea and infertility (3, 4). Within this milieu, extracellular vesicles (EVs), membrane-bound nanoparticles that transport proteins, nucleic acids and lipids, have emerged as key mediators of intercellular communication (5–8).

Platelets and neutrophils are prominent partners in chronic inflammation, amplifying each other’s activation (9). Their interplay is of clinical interest, because inflammatory–hemostatic components are explored as biomarkers, such as markers of neutrophil extracellular traps (NETs) in thrombosis (10), and as therapeutic targets, including platelet receptors and signaling pathways (11). In endometriosis, platelets are activated within lesions, where they promote fibrogenesis and local estrogen production, and antiplatelet therapy has been proposed as a non-hormonal strategy (12, 13). Neutrophils accumulate in the peritoneal environment, are thought to promote lesion initiation in part through NET release, and are present in menstrual effluent with increased proportions of aged and pro-angiogenic forms (14); NETs and granule contents, in turn, activate platelets (11, 15).

EV-based studies point to the same two cell types. Small EVs from peritoneal fluid are enriched in pathways of platelet activation, hemostasis and neutrophil degranulation, particles positive for platelet markers are more abundant in patients than in controls (16). Small EVs from lesions and plasma of patients with severe endometriosis likewise carry neutrophil-related pathways and increased platelet-associated markers (17). Neutrophils and platelets also communicate through EVs: vesicles released by each cell type can activate the other, modulating NET formation, activation state and effector functions (15, 18–20). Whether such EV-mediated crosstalk is detectable in the peritoneal microenvironment of endometriosis remains unexplored.

Bulk analytical approaches cannot resolve individual vesicle subpopulations, and thus vesicles carrying markers of more than one cell lineage (21, 22). A vesicle-based readout of leukocyte–platelet interaction therefore calls for a combination of markers: a particle carrying both a leukocyte and a platelet marker is a much narrower event than either marker alone. CD11b and CD18 are a rational choice for neutrophil-derived EVs. They assemble into the MAC-1 (αMβ2) integrin, through which neutrophils engage platelets, primarily via platelet glycoprotein Ibα and, in some settings, fibrinogen bound to αIIbβ3 (23, 24), and whose surface expression is regulated by activation (25). MAC-1 is also not a passive marker of the parent cell: in other contexts, its clustering is required for the biogenesis of pro-inflammatory neutrophil EVs and shapes their cargo (26–28), it is exposed on EVs from activated neutrophils (29), and neutrophil EVs increase CD11b/CD18 expression in recipient neutrophils (30). CD11b/CD18 also mediates the binding of platelet-derived microparticles to neutrophils (31). CD41a, the αIIb subunit of αIIbβ3, provides the platelet counterpart (32). These integrins have been detected individually on neutrophil- and platelet-derived EVs (28, 33), but their combined distribution has not been characterized at the single-vesicle level, nor in endometriosis.

We therefore designed an exploratory pilot study in three steps. First, we examined the spatial relationship between neutrophils and platelets in endometriotic lesions by multiplex immunohistochemistry (CD11b, CD18, CD61) and immunofluorescence (PSGL-1, P-selectin). Second, EVs from isolated and co-cultured neutrophils and platelets were profiled *in vitro* as a technical reference. Third, single-particle EV phenotyping (Single-Particle Interferometric Reflectance Imaging Sensor, SP-IRIS) was used to quantify the co-expression of CD11b or CD18 with CD41a on EVs from the peritoneal fluid of women with endometriosis and controls, and to test whether this pattern is compatible with neutrophil–platelet crosstalk. Beyond the biological question, the study aimed to establish and verify the soundness of a single-vesicle co-localization workflow that can be reused and benchmarked in other inflammatory EV contexts.

## Materials and Methods

### Immunohistochemistry and immunofluorescence analyses of endometriosis lesions

Four-micrometer–thick human tissue sections were deparaffinized, rehydrated, and unmasked using Novocastra Epitope Retrieval Solutions at pH 6 or pH 9 (Leica Biosystems) in a thermostatic bath at 98°C for 30 minutes. The sections were then brought to room temperature and washed in phosphate-buffered saline (PBS). After neutralization of the endogenous peroxidase with 3% H_2_O_2_ and Fc blocking with 0.4% casein in PBS (Leica Biosystems), the sections were incubated with primary antibodies.

The following primary antibodies were used for immunohistochemistry (IHC) and immunofluorescence (IF): rabbit monoclonal CD11b (clone EPR1344, 1:4000 pH9, catalog n. ab133357, Abcam), rabbit polyclonal CD18 (1:1000 pH9, catalog n. ab131044, Abcam), mouse monoclonal CD61 (clone 2F2, 1:50 pH9, catalog n. NCL-CD61-308, Leica Biosystems), mouse monoclonal PSGL-1 (clone KPL1, 1:1000 pH6, catalog n. sc-13535, Santa Cruz), and mouse monoclonal P-selectin (clone C34, 1:50 pH9, catalog n. NCL-CD62p-367, Leica Biosystems). For double and triple-marker stainings, following antigen retrieval, sections were incubated with sequential combination of primary antibodies. Detection was performed using the Opal Multiplex IHC kit (Akoya Biosciences), which enables sequential immunostaining of antibodies raised in the same species through tyramide signal amplification. After incubation with species-specific secondary antibody, the selected Opal fluorophore was applied, followed by microwave treatment in pH9 buffer for antibody stripping. The same procedure was repeated for the second primary antibody using a different Opal fluorophore. For triple-marker IHC/IF, chromogenic IHC staining was subsequently carried out using SignalStain Boost IHC Detection Reagent horseradish peroxidase (HRP)-conjugated (anti-mouse, produced in goat, Cell Signaling Technology).

DAPI (4’,6-diamidino-2-phenylindole) was used to counterstain nuclei. IHC and IF-stained slides were analyzed and imaged on a Zeiss Axioscope-A1 equipped with wide-field fluorescence module and Axiocam 503 Color camera (Zeiss).

### Isolation and characterization of primary cells and derived extracellular vesicles

The experimental workflow for the *in vitro* assays is schematically illustrated in **Figure 1**.

**Figure 1.**
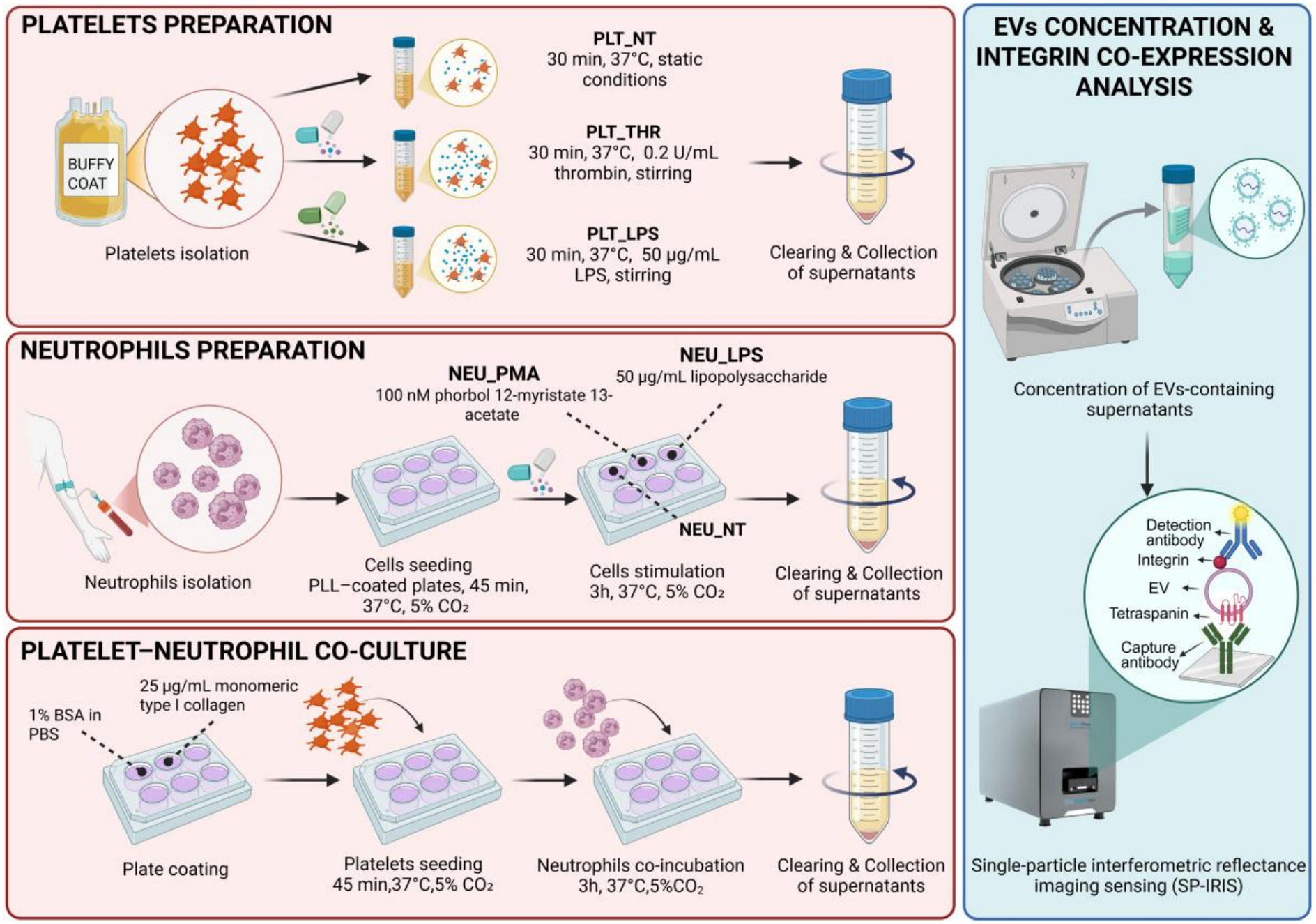
Schematic representation of the *in vitro* experimental workflow. Human platelets and neutrophils were isolated from healthy donors and cultured under resting or stimulated conditions to induce extracellular vesicles (EVs) release. Platelets were stimulated with either thrombin (0.2 U/mL) or lipopolysaccharide (LPS, 50 µg/mL), while neutrophils were stimulated with LPS (50 µg/mL) or phorbol 12-myristate 13-acetate (PMA, 100 nM). Platelet–neutrophil co-cultures were established on collagen- or BSA-coated plates to promote activated or resting platelet conditions, respectively. After platelet adhesion, neutrophils were added at a 10:1 platelet-to-neutrophil ratio, and co-cultures were incubated for 3 h to allow cell–cell interactions. Culture supernatants were then collected, cleared by centrifugation, and concentrated using centrifugal filter units to enrich EVs released under different conditions, prior to integrin co-expression analysis using SP-IRIS.

### Preparation of human platelets

Human platelets were isolated from fresh buffy coat units of healthy donors following previously described protocols with minor modifications (34). Briefly, 35 mL of buffy coat was diluted with 15 mL of Tyrode’s buffer (10 mM HEPES, 137 mM NaCl, 2.9 mM KCl, 12 mM NaHCO3, pH 7.4) and ACD (152 mM sodium citrate, 130 mM citric acid, 112 mM glucose) at a 10:1 ratio, and centrifuged at 120 × g for 15 min at room temperature. The platelet-rich plasma fraction was collected, supplemented with 0.2 U/mL apyrase (Sigma-Aldrich, Cat. No. A6132) and 1 µM prostaglandin E1 (PGE1) (Santa Cruz Biotechnology, CAS 745-65-3) and centrifuged at 750 × g for 15 min to pellet the platelets. The pellet was washed with PIPES buffer (20 mM PIPES, 137 mM NaCl, pH 6.5) and resuspended in Tyrode’s buffer containing 5.5 mM glucose, 1 mM CaCl2, and 0.5 mM MgCl2. Platelet concentration was adjusted to 1 × 10^9^ platelets/mL, and cells were allowed to rest for 30 min at 37°C before further use.

### Platelet-derived EV-enriched conditioned medium collection

Washed platelets (5 mL at 3 × 108 platelets/mL) were incubated for 30 min at 37°C under static conditions to harvest medium containing EVs released spontaneously by unstimulated cells. In parallel, an equal number of platelets was stimulated for 30 min at 37°C under continuous stirring with either 0.2 U/mL thrombin or 50 µg/mL lipopolysaccharide (LPS) (Sigma-Aldrich) to induce EV release. Platelet activation was halted by the addition of EDTA (10 mM final concentration), and samples were centrifuged at 1800 x g for 20 min at 4°C. The supernatants containing platelet-derived extracellular vesicles were collected and concentrated using centrifugal filter units with a 100kDa molecular weight cut-off (Corning, Cat. No. 431486). Multiple centrifugation rounds were performed at 4,000 × g for 10 minutes each at 4°C, until a final volume of approximately 100 µL was reached.

### Preparation of human neutrophils

Human neutrophils were isolated from 18 mL of peripheral blood collected from healthy volunteers within 1 h of donation, using EDTA as an anticoagulant. Neutrophil isolation was performed with the MACSxpress® Whole Blood Neutrophil Isolation Kit (Miltenyi Biotec, Cat. No. 130-104-434) according to the manufacturer’s instructions. Briefly, 8 mL of anticoagulated blood was mixed with 4 mL of freshly prepared isolation reagent mix at a 2:1 blood-to-reagent ratio, gently inverted three times, and incubated for 5 min at room temperature under continuous gentle rotation. Samples were then subjected to magnetic separation for 15 min, and the supernatants containing the enriched neutrophil fraction were carefully collected and transferred to fresh tubes for downstream applications.

### Neutrophil-derived EV-enriched conditioned medium collection

Isolated neutrophils were adjusted to 1 × 10^8^ cells/mL and seeded onto poly-L-lysine–coated six-well plates (1 mL per well) for 45 min at 37°C in 5% CO2 to allow adhesion. Cells were then stimulated for 3 h with either 50 µg/mL LPS or 100 nM phorbol 12-myristate 13-acetate (PMA) to promote the release of neutrophil-derived extracellular vesicles or left unstimulated to collect conditioned medium containing EVs released spontaneously by resting cells. Following incubation, culture supernatants were harvested, cleared by centrifugation at 1800 × g for 20 min at 4°C, and concentrated using centrifugal filter units with a 100kDa molecular weight cut-off. Multiple centrifugation rounds were performed at 4,000 × g and 4°C for 10 minutes each, until a final volume of approximately 100 µL was reached.

### In vitro platelet–neutrophil co-culture assays

Platelet–neutrophil co-cultures were established on six-well plates coated overnight with either 25 µg/mL monomeric type I collagen diluted in 0.1 M acetic acid or 1% BSA in PBS. Washed platelets were seeded at 1 × 10^9^ cells/mL (1 mL per well) and allowed to adhere for 45 min at 37°C in 5% CO2, promoting platelet activation on collagen-coated wells or maintaining quiescent conditions on BSA-coated surfaces. Neutrophils were then added at a 10:1 platelet-to-neutrophil ratio, as previously described (35, 36), and co-cultures were incubated for 3 h under the same conditions to allow platelet-neutrophil interactions. Culture supernatants were subsequently harvested, cleared by centrifugation at 1800 × g for 20 min, and concentrated using centrifugal filter units as previously described.

### Study population and characteristics

Peritoneal fluid was collected from 12 women with endometriosis and 12 controls undergoing elective laparoscopy at the IRCCS Burlo Garofolo. Women with endometriosis were enrolled during preoperative assessment for suspected disease associated with pelvic pain or infertility; all had histologically confirmed endometriosis, and 11 of 12 had stage IV disease (**Table 1**).

**Table 1.** Peritoneal fluid collection: clinical characteristics of endometriosis patients.

| **Subject ID** | **Symptoms / Medical history** | **Endometriosis phenotype** | **Disease stage** | **Associated condition (Y/N)** | **Age (years)** | **BMI (kg/m²)** | **Comorbidities (Y/N)** | **Hormonal treatment use (Y/N)** | **Adjunctive treatments (Y/N)** | **Smoking status (Y/N)** |
|---|---|---|---|---|---|---|---|---|---|---|
| Endo#1 | Refractory pelvic pain | Deep infiltrating endometriosis | IV | Y (Adenomyosis) | 40 | 17.3 | Y (Primary infertility; hypothyroidism; anxiety-depression syndrome) | Y (Progestin) | N | N |
| Endo#2 | Refractory pelvic pain | Deep infiltrating endometriosis, ovarian endometriosis | II | Y (Adenomyosis) | 28 | 22.3 | Y (chronic gastritis; allergic rhinitis) | N | Y (Corticosteroids) | Y |
| Endo#3 | Symptomatic pelvic endometriosis | Ovarian endometriosis | IV | N | 43 | 18 | N | N | Y (NSAIDs) | N |
| Endo#4 | Refractory pelvic pain | Deep infiltrating endometriosis, ovarian endometriosis | IV | Y (Adenomyosis) | 46 | 18 | N | N | N | N |
| Endo#5 | Refractory pelvic pain | Deep infiltrating endometriosis | IV | Y (Adenomyosis) | 34 | 24.1 | N | Y (Progestin) | N | Y |
| Endo#6 | Refractory pelvic pain | Deep infiltrating endometriosis, ovarian endometriosis | IV | Y (Adenomyosis) | 51 | 18 | N | N | Y (NSAIDs) | N |
| Endo#7 | Symptomatic pelvic endometriosis | Deep infiltrating endometriosis | IV | Y (Adenomyosis; haemorrhagic corpus luteum) | 36 | 21.8 | N | N | N | N |
| Endo#8 | Refractory pelvic pain | Deep infiltrating endometriosis, ovarian endometriosis | IV | N | 26 | 22.3 | N | Y (Progestin) | Y (NSAIDs) | N |
| Endo#9 | Refractory pelvic pain | Deep infiltrating endometriosis, ovarian endometriosis | IV | Y (Adenomyosis) | 39 | 19.3 | N | Y (Progestin) | N | N |
| Endo#10 | Refractory pelvic pain | Deep infiltrating endometriosis | IV | Y (Adenomyosis) | 46 | 20.2 | N | Y (Progestin) | N | N |
| Endo#11 | Refractory pelvic pain | Deep infiltrating endometriosis, ovarian endometriosis | IV | Y (Adenomyosis) | 35 | 25.1 | N | N | N | Y |
| Endo#12 | Refractory pelvic pain | Deep infiltrating endometriosis | IV | Y (Adenomyosis) | 35 | 25.35 | Y (Skin rashes) | N | Y (Antibiotic) | Y |

Controls underwent laparoscopy for uterine leiomyomas (n = 1), tubal ligation (n = 1), uterine fibromatosis (n = 5) or uterine myomatosis (n =5) and had no evidence of endometriosis at surgery (**Table 2**). Blood-free intraperitoneal fluid was collected at the beginning of the procedure, before any manipulation of the pelvic organs. Samples were stored at -80°C; As previously described, hemoglobin levels were measured in all the samples to determine the presence of blood contamination (37). Only uncontaminated samples were included.

**Table 2.**
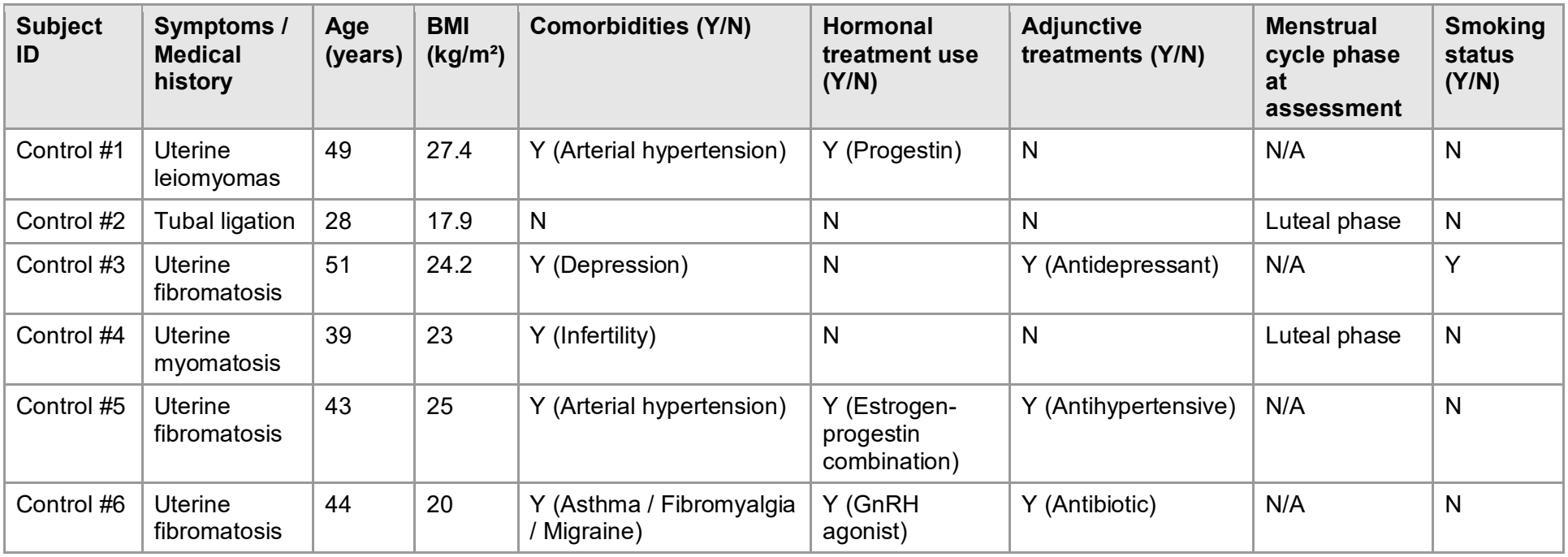
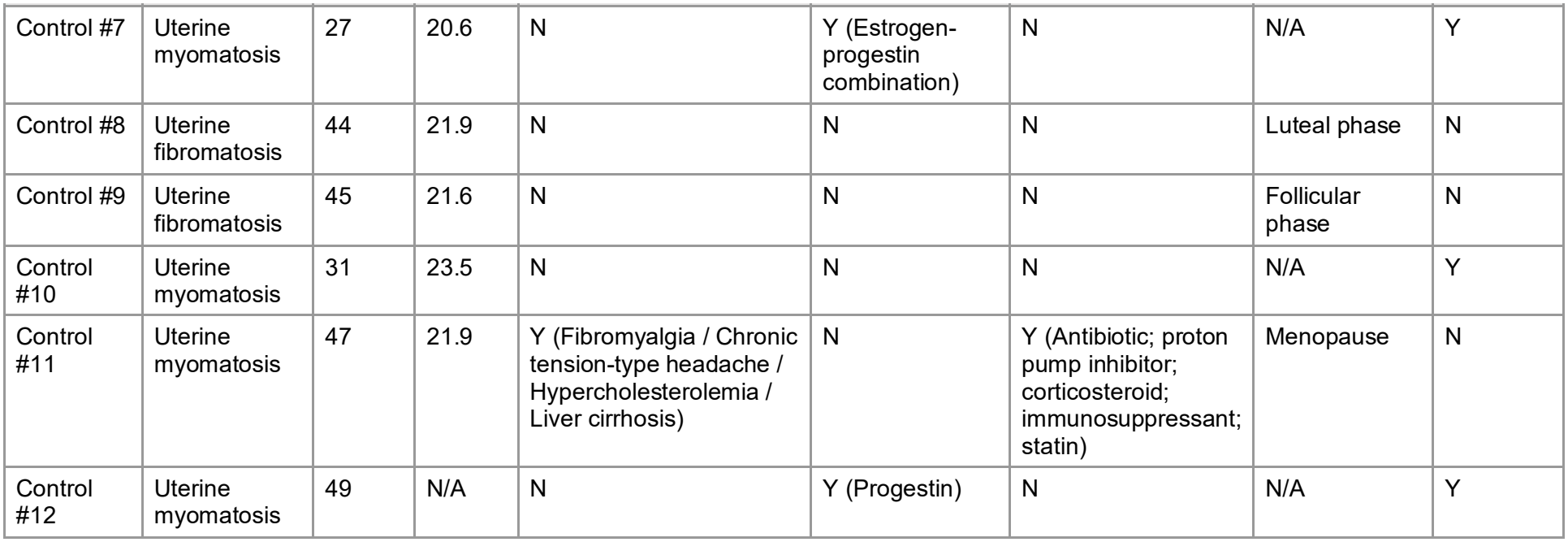
Peritoneal fluid collection: clinical characteristics of control patients.

| **Subject ID** | **Symptoms / Medical history** | **Age (years)** | **BMI (kg/m²)** | **Comorbidities (Y/N)** | **Hormonal treatment use (Y/N)** | **Adjunctive treatments (Y/N)** | **Menstrual cycle phase at assessment** | **Smoking status (Y/N)** |
|---|---|---|---|---|---|---|---|---|
| Control #1 | Uterine leiomyomas | 49 | 27.4 | Y (Arterial hypertension) | Y (Progestin) | N | N/A | N |
| Control #2 | Tubal ligation | 28 | 17.9 | N | N | N | Luteal phase | N |
| Control #3 | Uterine fibromatosis | 51 | 24.2 | Y (Depression) | N | Y (Antidepressant) | N/A | Y |
| Control #4 | Uterine myomatosis | 39 | 23 | Y (Infertility) | N | N | Luteal phase | N |
| Control #5 | Uterine fibromatosis | 43 | 25 | Y (Arterial hypertension) | Y (Estrogen-progestin combination) | Y (Antihypertensive) | N/A | N |
| Control #6 | Uterine fibromatosis | 44 | 20 | Y (Asthma / Fibromyalgia / Migraine) | Y (GnRH agonist) | Y (Antibiotic) | N/A | N |
| Control #7 | Uterine myomatosis | 27 | 20.6 | N | Y (Estrogen-progestin combination) | N | N/A | Y |
| Control #8 | Uterine fibromatosis | 44 | 21.9 | N | N | N | Luteal phase | N |
| Control #9 | Uterine fibromatosis | 45 | 21.6 | N | N | N | Follicular phase | N |
| Control #10 | Uterine myomatosis | 31 | 23.5 | N | N | N | N/A | Y |
| Control #11 | Uterine myomatosis | 47 | 21.9 | Y (Fibromyalgia / Chronic tension-type headache / Hypercholesterolemia / Liver cirrhosis) | N | Y (Antibiotic; proton pump inhibitor; corticosteroid; immunosuppressant; statin) | Menopause | N |
| Control #12 | Uterine myomatosis | 49 | N/A | N | Y (Progestin) | N | N/A | Y |

Endometriotic lesion samples were selected from a retrospective database created by the IRCCS Burlo Garofolo, comprising specimens from patients who had undergone surgery for endometriosis. Tissue from 3 patients was used in the present study.

The study on peritoneal fluid was approved by the Institutional Review Board of the Institute for Maternal and Child Health IRCCS Burlo Garofolo, Trieste, Italy (Protocol IRB-BURLO 07/2023, 31.08.2023). The use of tissue samples was approved by the same Institutional Review Board (IRB-BURLO 01/2022, 09.02.2022). All participants, including controls, gave written informed consent.

### Antibody microarrays for single-vesicle detection and phenotyping

Single-vesicle detection and phenotyping were performed using the Single-Particle Interferometric Reflectance Imaging Sensor (SP-IRIS). Samples were initially centrifuged at 2000 × *g* for 20 min. Subsequently, 15 µL of each undiluted sample were incubated for 4 h at room temperature in a humid chamber on commercial silicon chips (Leprechaun Exosome Human Plasma Kit, Ref. 251-1045, Unchained Labs, Pleasanton, CA, USA). Chips were pre-spotted in triplicate with capture antibodies against the tetraspanins CD9, CD63, and CD81, the platelet marker CD41a, and mouse IgG as an isotype control. Following the first incubation step, chips were washed in PBS for 5 min, rinsed with 2 mM MgCl2, and dried. Chips were then further incubated for 1 h with a mixture of fluorescently labeled detection antibodies: anti-CD18 Alexa Fluor^®^ 647 (AB316944, Abcam, Cambridge, UK), anti-CD11b Alexa Fluor^®^ 488 (AB307387, Abcam), and anti-CD81-CF555 (provided in the Leprechaun Exosome Human Plasma Kit, Unchained Labs). All detectors were diluted 1:500 in PBS. After immunostaining, chips were washed and dried prior to imaging. Fluorescent and interferometric images were acquired using the ExoView R100 reader (NanoView Biosciences, Boston, MA, USA) with nScan software.

### Statistical analysis of ExoView-derived data

Technical quality assessment of ExoView data considered: (i) insufficient particle counts per capture spot (below the assay detection threshold), (ii) high background signal or non-specific binding exceeding negative control levels, (iii) poor spot quality or imaging artifacts (e.g., uneven illumination, focus issues, or debris interfering with particle detection), and (iv) failure of internal quality controls or antibody capture performance. Data were processed using ExoView Analyzer software, and for each chip, the signal corresponding to the negative control (mouse IgG) was subtracted from all specific capture probes. Only particles showing overlap between fluorescence (either single, double or triple-positive) and interferometric signals were considered to exclude false positives. Fluorescent detection was used to quantify CD18, CD11b, and CD81 expression, as well as to identify double- and triple-positive co-localization classes. Particles were assigned to seven mutually exclusive fluorescence classes (CD18, CD81 and CD11b single-positive; CD18/CD81, CD18/CD11b and CD81/CD11b double-positive; CD18/CD81/CD11b triple-positive), and each class was expressed as a percentage of the fluorescence-positive particles captured on the corresponding antibody spot, so that the seven classes sum to 100% within each sample and capture. Marker-level totals were not computed for the clinical statistical analysis. All 24 exported clinical samples were retained during statistical processing.

Statistical analysis of ExoView-derived data was performed at the biological-sample level. Individual particles and technical spots were not treated as independent experimental units. For each capture probe, analyses used the exported percentages of the seven fluorescence classes, which sum to 100% within each sample and capture. Comparisons were performed between control peritoneal-fluid samples and endometriosis samples.

For each capture/feature/group combination, descriptive statistics included sample size, mean, sample standard deviation, median, interquartile range, minimum and maximum. Two-group comparisons used two-sided Welch’s *t*-test as the primary contrast, with the two-sided Wilcoxon rank-sum test (normal approximation with continuity correction) as a sensitivity analysis. Analyses used the seven mutually exclusive fluorescence co-localization classes (CD18, CD81 and CD11b single-, double- and triple-positive) on each of four capture probes (CD9, CD63, CD81 and CD41a), yielding 28 features per sample; the seven classes sum to 100% within each sample and capture. Two-sided permutation tests of the unstudentized mean difference were used as additional sensitivity analyses, based on 10,000 unrestricted label shuffles. Effect sizes were estimated using Hedges’ *g* for standardized mean differences and Cliff’s *δ* for distributional separation. Pointwise 95% percentile bootstrap confidence intervals for mean differences used 2,000 resamples of the pooled sample-level records, without group stratification.

Nominal permutation p-values were used for the annotations in Figure 8 and for the volcano plot in Figure 9. All displayed p-values are unadjusted and exploratory. Benjamini–Hochberg adjustment across the 28 features was assessed separately for each test type (adjusted p-values denoted q). No feature met global q < 0.05; for the four selected classes, Welch q = 0.3171 and permutation q = 0.2429.

The main exploratory EV signature was summarized using sample-level boxplots of selected CD18/CD11b-associated co-localization variables and an effect-size volcano plot. The volcano plot displayed Hedges’ *g* on the x-axis and −log10 nominal permutation p-values on the y-axis; point size reflected the absolute mean difference in percentage points, point color identified the EV-signal class and point transparency encoded the level of statistical evidence. This representation was used to place the CD18/CD41a increase and the CD63-associated CD11b reductions within the global SP-IRIS feature space.

For the *in vitro* arm, total captured particles and CD18-positive and CD11b-positive percentages were summarized after averaging technical duplicates. Given the technical-replicate design, no inferential tests were applied and the in vitro data are descriptive.

### Extracellular vesicle characterization by nanoparticle tracking analysis (NTA)

The size distribution and particle concentration of EVs were assessed by nanoparticle tracking analysis (NTA) using a NanoSight NS300 instrument (Malvern Instruments, UK) equipped with a 532 nm laser. Prior to measurement, EV samples were diluted in filtered PBS to a final volume of 1 mL and analyzed within 15 min of preparation. For each sample, three 60 s videos were acquired under continuous flow, with the camera level set at 10. Measurements were performed at room temperature (<25 °C), maintaining a particle count of 20–120 per frame. Video recordings were p rocessed using NTA software version 3.4, applying a detection threshold of 5. Particle concentration (particles/mL) and size distribution parameters, including mean, mode, and median diameter, were determined. Data visualization and statistical analyses were performed using GraphPad Prism 6.

### Atomic Force Microscopy (AFM)-based single-particle morphometry

AFM imaging and particle profiling were performed according to MISEV2023 guidelines (38), as previously described (39). Briefly, imaging was performed on particles immobilized on poly-L-lysine (PLL)-functionalized borosilicate glass substrates, in PeakForce mode, using ScanAsyst-Fluid+ probes (Bruker, USA), with applied forces kept below 500 pN and scanning velocities <5 µm/s. Background subtraction was performed using Gwyddion 2.58 (40).

Quantitative AFM analysis was performed by depositing 5-µL aliquots of each sample onto freshly prepared PLL-functionalized substrates. At least six 5 × 5 µm AFM images were acquired at random positions on each sample, verifying sample deposition homogeneity. Images from the same sample were then pooled for the quantification of particle surface density and morphometric characteristics.

All depositions were performed under identical conditions, including sample volume (5 µL), incubation time (120 min), and temperature (4 °C); Due to this, the measured surface density of deposited particles can be assumed to be proportional to their concentration in the original solution (41).

Quantitative particle morphometry was performed according to heuristics and methods described in detail previously (42), to recover the surface contact angle (CA) and equivalent solution diameter (D_eq_) of individual particles.

## Results

### Neutrophil–platelet clusters are observed in stromal and perivascular regions of endometriotic lesions

In the context of endometriosis, and because MAC-1 is the integrin through which leukocytes engage platelets, we first characterized the cellular composition of the inflammatory microenvironment to confirm the co-presence of neutrophils and platelets within endometriotic lesions, before examining the EVs released by these populations. To this end, biopsy-derived tissue samples were analyzed at the cellular level. Following confirmation of their coexistence, we subsequently focused on the characterization of extracellular vesicles released by these cell populations in the milieu.

Combined triple IHC/IF staining was used to define the spatial organization of inflammatory infiltrates within endometriotic lesions and to assess whether leukocyte and platelet markers were distributed independently or within shared tissue compartments. CD11b and CD18, the two subunits of the MAC-1 integrin complex, were used to identify neutrophils, whereas CD61 was used as a platelet marker. Notably, CD41a and CD61 are not independent markers but respectively correspond to the αIIb (GPIIb) and β3 (GPIIIa) subunits of the same platelet integrin receptor (αIIbβ3), the major mediator of fibrinogen binding and platelet adhesion. Co-staining for CD11b, CD18, and CD61 demonstrated a consistent spatial association between both CD11b+ and CD18+ neutrophils and CD61+ platelet-derived elements across all analyzed samples. This pattern supported the presence of myeloid cell-platelet aggregates within the endometriotic tissue microenvironment, rather than isolated inflammatory or platelet components distributed in a purely scattered fashion. The concomitant detection of CD11b and CD18 identified cells with a Mac-1-compatible myeloid phenotype, while the proximity of these cells to CD61+ elements indicated a close spatial relationship with platelet-associated structures. These aggregates appeared to display a non-random distribution. Rather than being uniformly dispersed throughout the lesion, they were preferentially observed in stromal regions adjacent to or surrounding vascular structures, suggesting that the vascular compartment may represent a privileged site for leukocyte-platelet contact within endometriotic lesions. This perivascular enrichment is consistent with the presence of defined inflammatory niches, in which local tissue architecture may facilitate cell recruitment, retention, and reciprocal interaction. The organization of CD11b+-CD18+ cells and CD61+ platelet elements in these areas therefore suggests that the endometriotic stroma is not only a passive inflammatory background, but a structured microenvironment capable of supporting spatially restricted cellular crosstalk (**Figure 2**).

**Figure 2.**
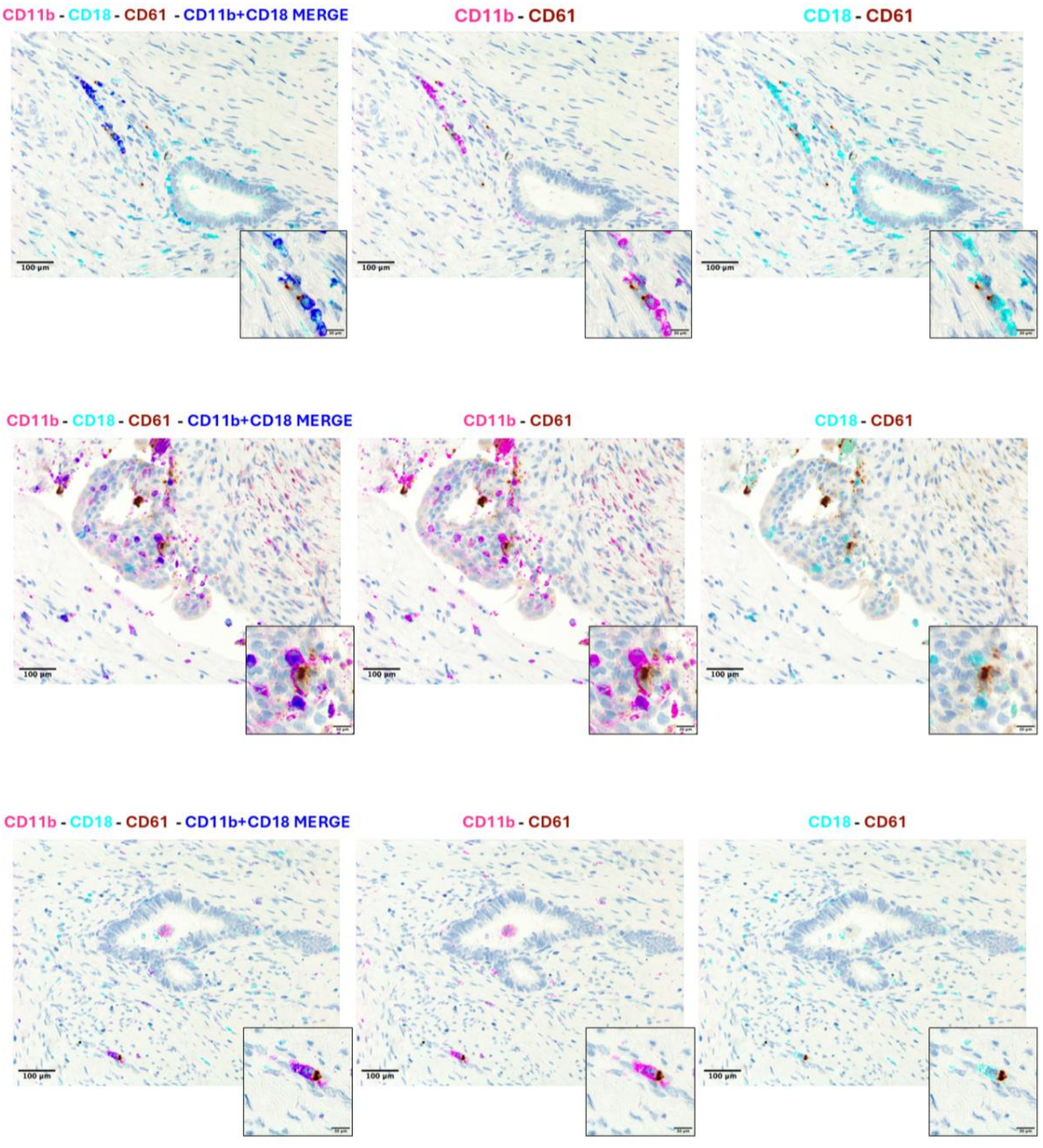
Representative microphotographs of immunohistochemistry/immunofluorescence staining for CD11b (pink), CD18 (cyan) and CD61 (brown) in endometriosis tissue samples highlighting cross-talk between CD11b^+^ and CD18^+^ MAC-1 expressing cells and CD61+ expressing platelets. Original Magnification, × 200. Scale bars 100 µm.

To further investigate the molecular basis of these associations, double immunofluorescence staining for PSGL-1 and P-selectin was performed. PSGL-1–positive leukocytes were frequently found in close apposition to P-selectin–expressing structures, providing additional support for the involvement of canonical adhesion pathways known to mediate leukocyte–platelet interactions. The spatial proximity between these markers reinforces the interpretation that the observed aggregates may reflect active adhesive processes, rather than passive juxtaposition of inflammatory cells and platelet elements within densely infiltrated tissue. In this context, the PSGL-1/P-selectin axis provides a biologically plausible mechanism for the stabilization of leukocyte–platelet contacts *in situ*, complementing the CD11b/CD18/CD61 staining pattern (**Figure 3**).

**Figure 3.**
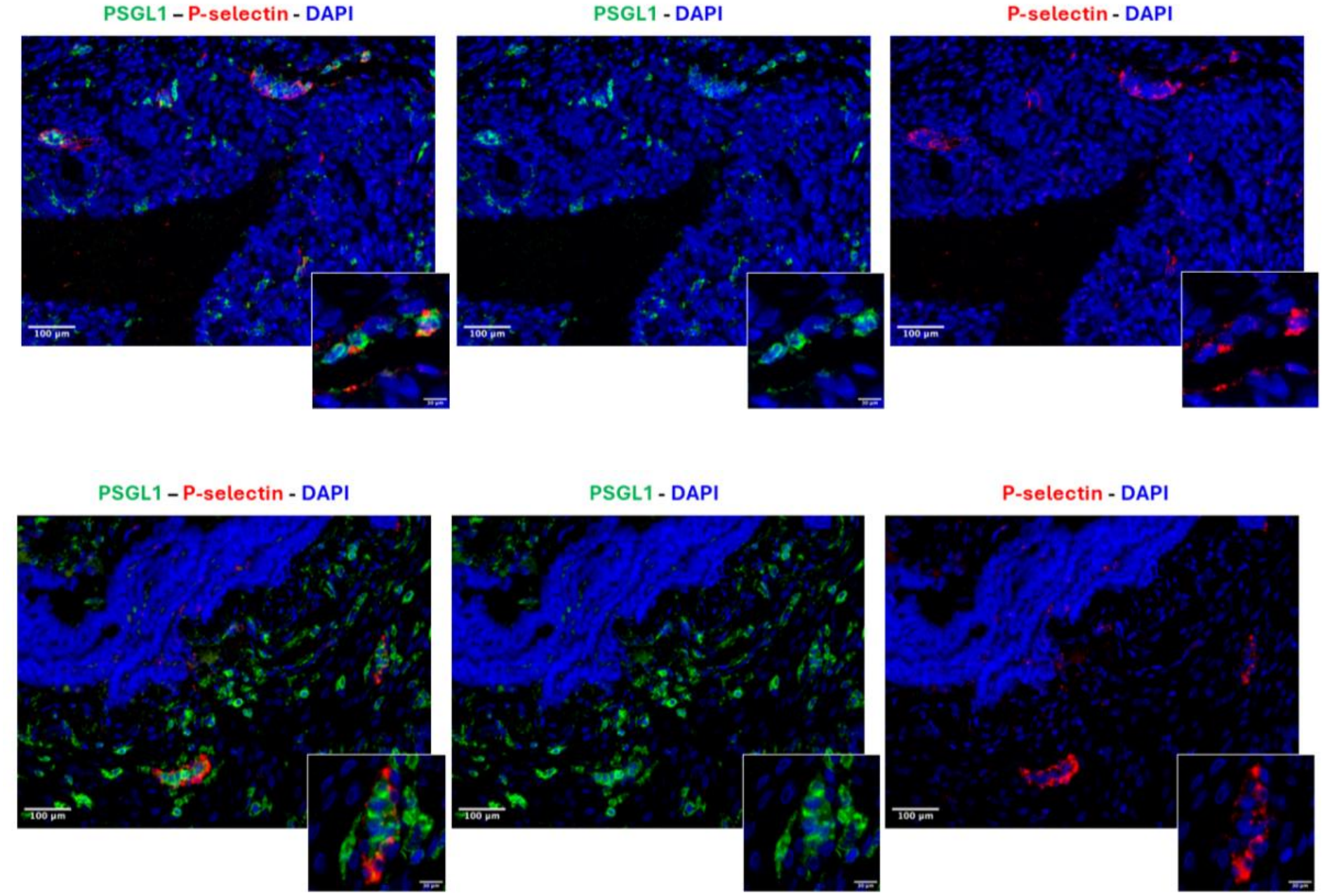
Double-marker immunofluorescence staining of PSGL-1 (green signal) and P-selectin (red signal) showing a close spatial proximity between PSGL-1-expressing immune cells and P-selectin-positive endothelial or platelet microaggregates.

Collectively, these findings indicate that neutrophils and platelets form structured, spatially confined clusters within endometriotic lesions. Their preferential localization in perivascular stromal regions, together with the expression of key adhesion molecules, suggests a regulated cellular organization within the lesion microenvironment. This organization may contribute to the maintenance of local inflammation by promoting close-range interactions between innate immune cells and platelet elements. Without implying causality beyond the present histological evidence, the observed spatial arrangement supports a model in which neutrophil-platelet crosstalk participates in shaping the inflammatory and vascular niches of endometriotic tissue, potentially contributing to sustained inflammation, vascular remodeling, and lesion persistence. Importantly, MAC-1 staining identified neutrophils that co-localize with platelets in situ; this provides the tissue rationale for using CD11b and CD18, together with the platelet integrin CD41a, as markers for the analysis of EVs described below.

### *In vitro* characterization of EV signatures from isolated and interacting neutrophils and platelets

Having shown that MAC-1+ neutrophils and platelets are in contact in endometriotic lesions, we asked whether this interaction can be traced at the vesicular level. To investigate the mechanisms underlying cellular interactions in inflammatory environments, we focused on EVs as key mediators of intercellular communication released by the principal effector cells, namely neutrophils and platelets. We first performed *in vitro* validation experiments to define the surface phenotypes of lineage-specific EVs. Neutrophil-derived EVs are identified by the presence of the MAC-1 integrin complex (CD11b/CD18), while platelet-derived EVs are characterized by the expression of the αIIbβ3 integrin, assessed through its CD41a subunit. Detection of these markers on EVs is consistent with their cellular origin and may reflect quantitative changes in vesicle release in response to specific stimuli. Moreover, co-culture of neutrophils and platelets resulted in the production of EV populations differing in both abundance and marker profile, compatible with a modulation of vesicle release by cellular cross-talk.

We selectively analyzed vesicles harvested from isolated platelets, isolated neutrophils, and their respective co-cultures. These experiments, based on technical replicates and conducted under various stimulatory conditions (as described in Materials and Methods), were designed to define the capture- and marker-dependent behavior of the assay on well-defined cellular sources, and were interpreted as technical and mechanistic support rather than an independently powered inferential experiment.

Initial characterization by NTA confirmed the successful isolation of vesicular particles across all experimental conditions. Particle concentrations ranged from 1.0 × 10^10^ to 2.25 × 10^10^ particles/mL, with stimulated cells generally releasing higher particle numbers than their respective untreated controls (**Figure 4**, **Supplementary Figure S1**). Despite these differences in abundance, the median particle size remained remarkably consistent within each cell type, averaging approximately 185 nm for platelet-derived EVs and 150 nm for neutrophil-derived EVs (**Figure 4b**). EVs derived from platelet-neutrophil co-cultures displayed intermediate size characteristics, reflecting the coexistence of vesicle populations released by both cellular sources. These observations suggest that cellular activation primarily affects EV yield rather than the overall size profile of the released vesicles.

**Figure 4.**
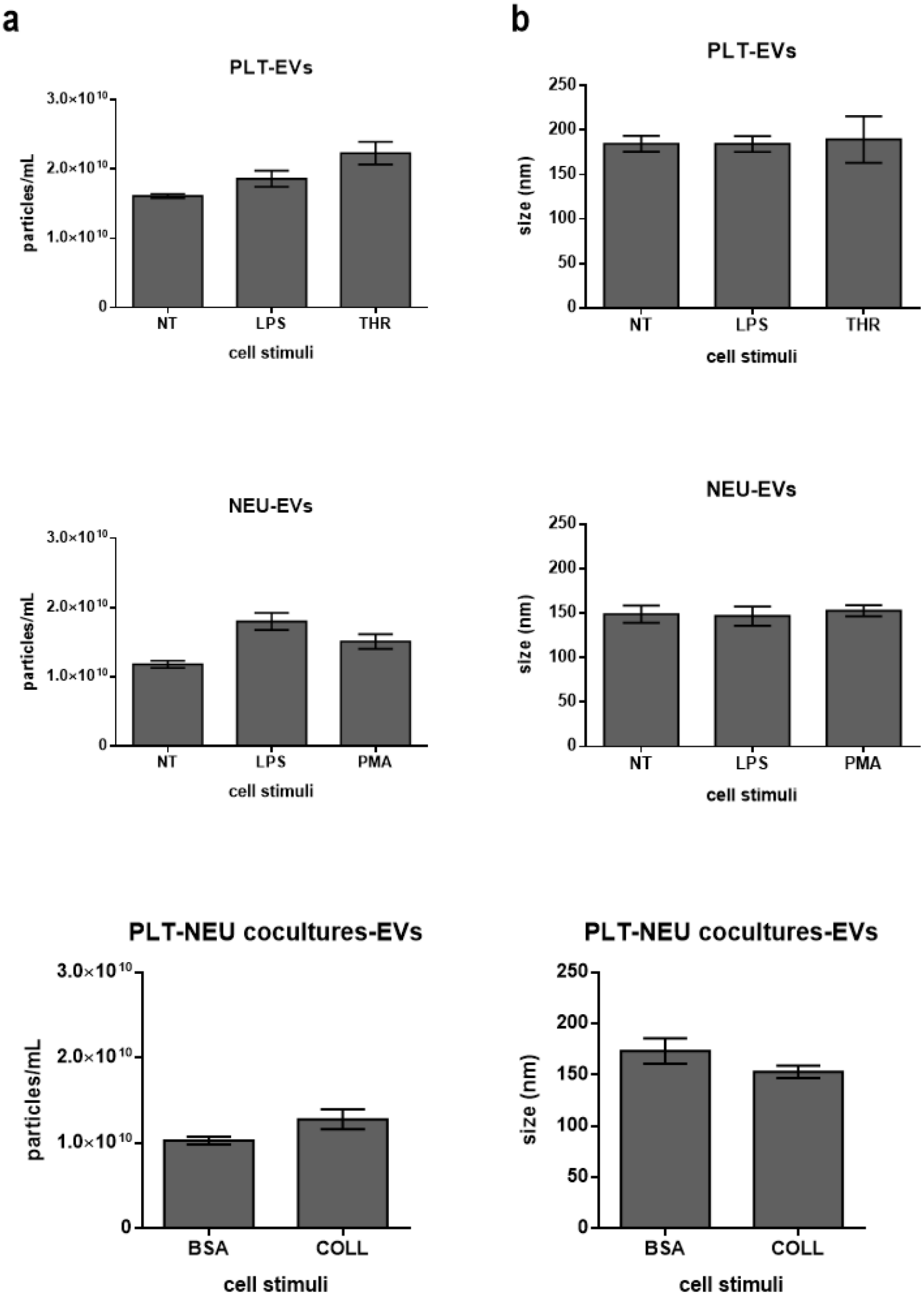
Nanoparticle tracking analysis (NTA) of EVs isolated from platelet cultures (PLT-EVs), neutrophil cultures (NEU-EVs) and platelet–neutrophil co-cultures (PLT-NEU co-culture EVs). (a) Particle concentration (particles/mL). (b) Median particle size (diameter, nm). Platelets were left non-treated (NT) or stimulated with thrombin (THR) or lipopolysaccharide (LPS); neutrophils were left non-treated (NT) or stimulated with LPS or phorbol 12-myristate 13-acetate (PMA); co-cultures were established on collagen- (COLL) or bovine serum albumin (BSA)-coated plates. Measurements were performed in technical triplicate and are expressed as mean ±SD.

Despite some expected quantitative differences compared with NTA measurements, AFM imaging and morphometry (**Figure 5**) supported the same overall conclusions: the presence of particles with nanomechanical characteristics compatible with intact vesicles in all samples, a consistent modal particle size across samples, and differences in EV abundance among samples. Notably, AFM images reveal morphological features qualitatively consistent with the additives used: abundant, small globular particles in thrombin-treated samples; large aggregates of vesicular and non-vesicular material in collagen-treated samples; and additional amorphous material in PMA-treated samples.

**Figure 5.**
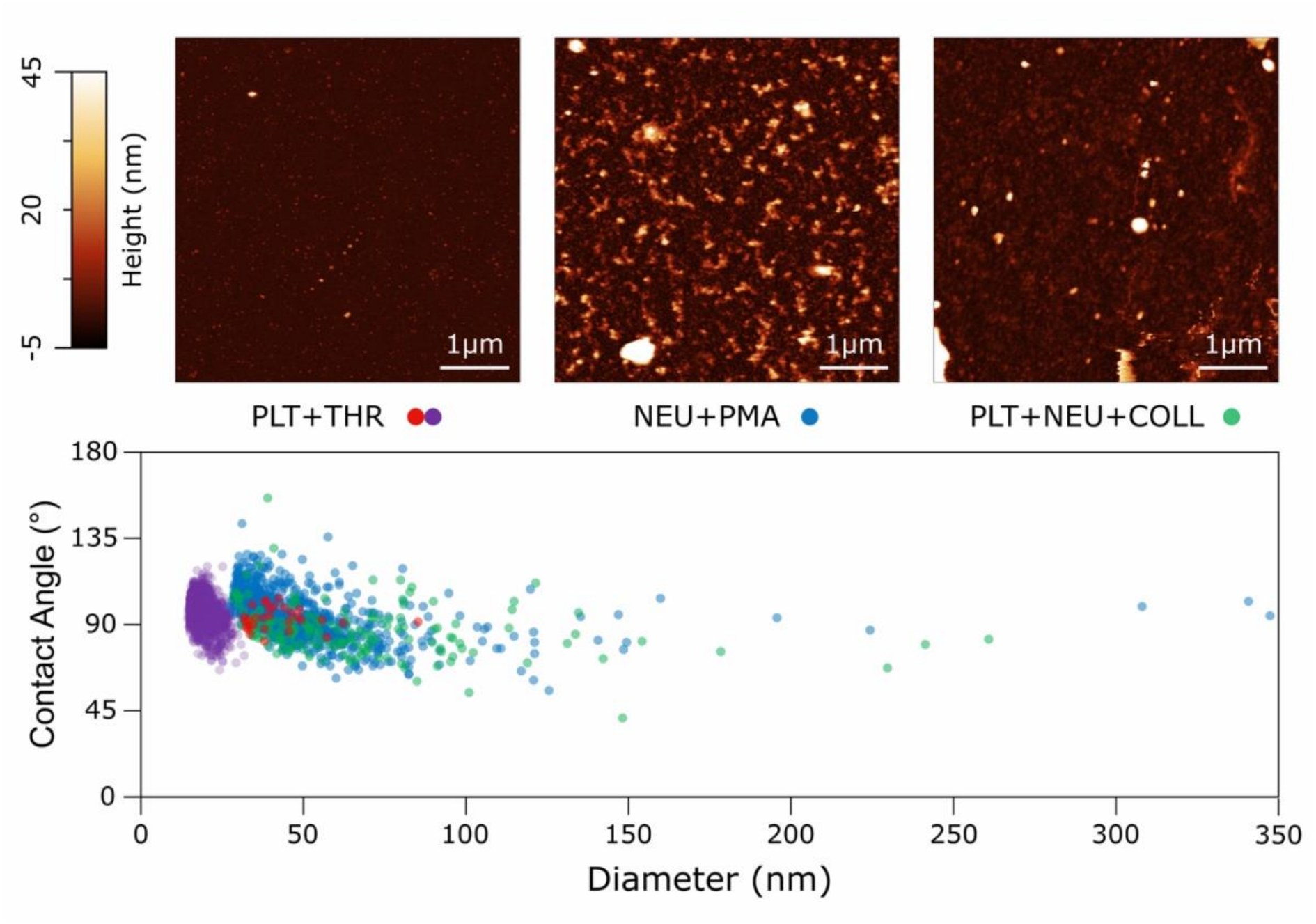
AFM imaging and single-particle morphometry of EV isolates. Upper panels: representative AFM images of PLT+THR, NEU+PMA, and (PLT/NEU)+COLL samples. All samples exhibit morphological features qualitatively consistent with the respective additives. Lower panel: quantitative morphometric analysis of particles detected across all samples. Each point represents an individual particle, positioned according to its contact angle (an indicator of mechanical stiffness) and equivalent spherical diameter, calculated from its surface area. For intact EVs, the latter corresponds to their geometrical diameter in solution. The PLT+THR sample displays two discrete particle clusters corresponding to putative EVs (red) and small non-vesicular globules (purple). PLT, platelets; NEU, neutrophils; THR, thrombin; PMA, phorbol 12-myristate 13-acetate; COLL, collagen.

As previously discussed (41), the relative abundance of particles in EV isolates can be roughly estimated by preparing all samples under strictly controlled, consistent deposition conditions and comparing the resulting surface densities of specific particle populations; by restricting this analysis to intact EVs identified through AFM imaging, differences in the abundance of non-vesicular material can be excluded from the comparison. Based on this approach, the abundance of intact EVs is estimated to be approximately one order of magnitude higher in isolates derived from neutrophils than in those derived from platelets, while mixed samples exhibit intermediate values, as expected.

Single-particle quantitative morphometry (**Figure 5**) revealed that intact EVs from all samples exhibited the expected right-skewed log-normal size distribution (43, 44), with a common diameter mode of approximately 50 nm and maximum observed diameters of up to 300 nm. Most EVs exhibited contact angles in the 70°–120° range, consistent with mechanical compliances typically observed for intact EVs under these experimental conditions (39). The small, non-vesicular globules observed in thrombin-additioned samples appeared as a cluster of particles centered at an average size of around 20nm.

**Figure 6** summarizes the quantitative data on the average total particles captured per spot, highlighting that capture-probe yield is strongly dependent on the cellular system and activation context. Platelet–neutrophil co-cultures showed the highest particle counts on CD41a and CD9 capture spots, particularly under collagen activation (mean CD41a: 7132.5; mean CD9: 6011.5), while BSA co-cultures also exhibited elevated yields (mean CD41a: 5778.0; mean CD9: 5309.0). In contrast, isolated neutrophils produced substantially lower CD41a-captured particle counts. The numbers of neutrophils (1 × 10^8^) and platelets (1.5 × 10^9^) used in monoculture were selected to approximate their relative abundance in physiological blood conditions. Notably, CD41a-captured vesicles resulted markedly enriched in platelet conditions, further supporting the specificity of CD41a in distinguishing platelet-derived EVs from those of neutrophil origin. In co-cultures, although lower cell numbers were used (1×10^9^ platelets and 1×10^8^ neutrophils), an increase in total EV production was observed, consistent with the possibility that platelet–neutrophil interaction enhances vesicle release. CD63 capture increased upon activation in both neutrophils and co-cultures, consistent with an activation- or degranulation-associated vesicle fraction, suggesting that this marker reflects degranulation processes in both cell types. Similarly, CD9 was more highly expressed in platelet-derived EVs compared to neutrophil-derived ones, whereas CD81^+^ EVs were detected at lower levels across all conditions. Overall, these *in vitro* particle-count profiles support the biological plausibility of platelet-associated capture signals and suggest that platelet–neutrophil interactions may amplify detectable EV release in mixed cellular contexts.

**Figure 6.**
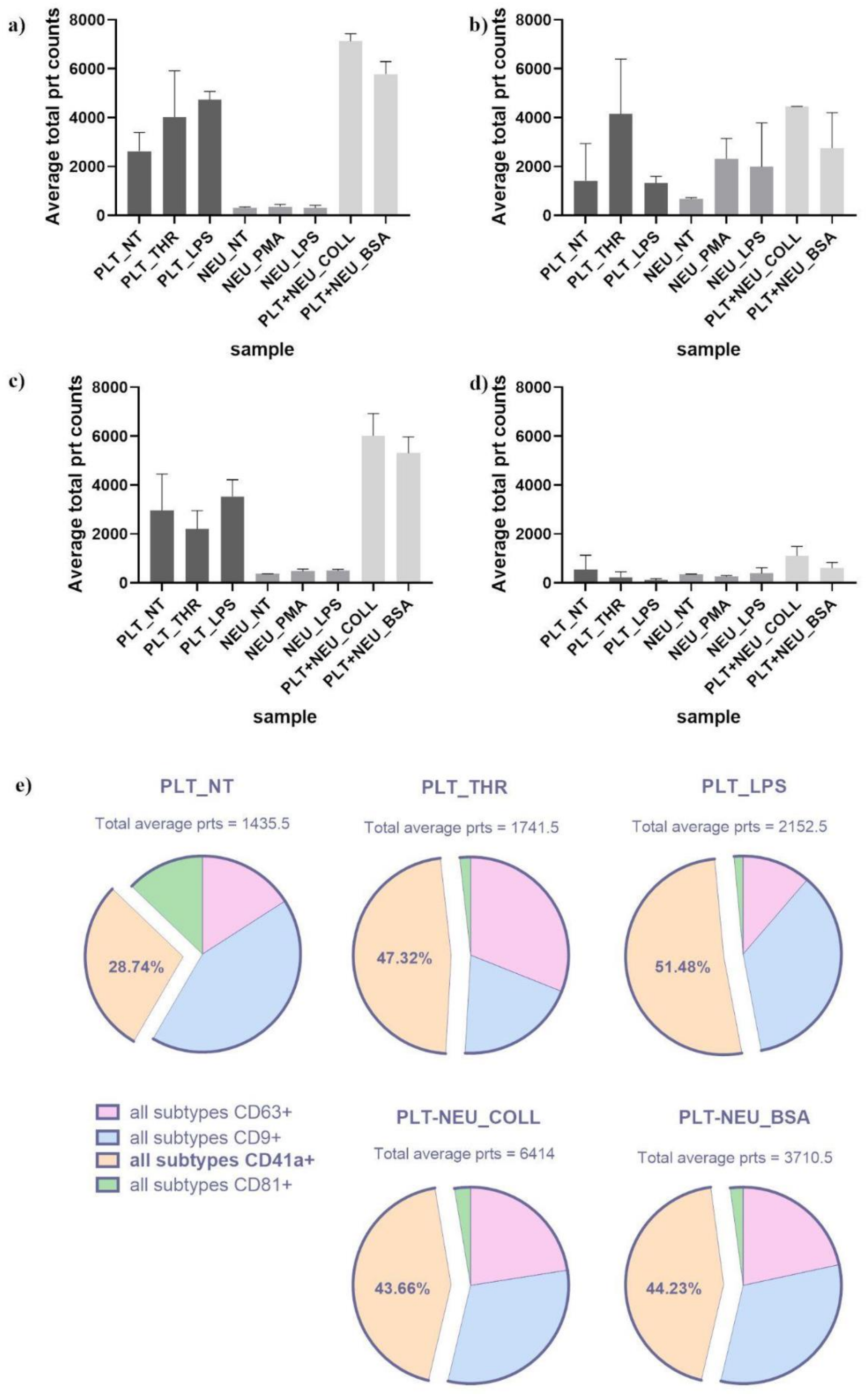
Quantitative analysis of extracellular vesicles (EVs) captured on specific antibody spots. Total particle counts were measured across four distinct capture spots: CD41a (**a**), CD63 (**b**), CD9 (**c**), and CD81 (**d**) EVs were isolated from the supernatants of monocultures containing 1.5×10^9^ platelets (PLT) or 1×10^8^ neutrophils (NEU), and from co-cultures (PLT+NEU) consisting of 1×10^9^ PLTs and 1×10^8^ NEUs. Data represent the average total particle counts under various stimulation conditions (NT: non-treated; THR: thrombin; LPS: lipopolysaccharide; PMA: phorbol 12-myristate 13-acetate) and co-culture activations (COLL: collagen; BSA: bovine serum albumin). Analysis of total particles of platelet origin in mono- and co-cultures showed an increase in particles captured by the CD41a antibody probe (**e**), indicating an expansion of this subpopulation under all tested platelet stimulation conditions and in the co-culture. Similar to CD41a, CD9 was predominantly expressed on platelet-derived EVs, whereas CD81^+^ EVs were detected in lower numbers. CD63^+^ EVs showed a marked increase following activation in both cell types, likely reflecting degranulation-related vesicle release. Notably, despite the lower cell density in co-cultures compared to PLT monocultures, an overall increase in EV production was observed, compatible with enhanced EV release upon cellular activation. Data are presented as mean ± SD.

Analysis of the percentages of CD18+ and CD11b+ EV subpopulations across the in vitro conditions revealed distinct co-localization patterns (**Figure 7**). Among CD41a-captured EVs, the proportion of CD18+ particles was low in platelet monocultures, whereas it increased consistently in both neutrophil monocultures and platelet–neutrophil co-cultures. CD11b showed a different profile: in platelet monocultures, the baseline proportion of CD11b+ particles on CD41a capture was substantially higher than that of CD18+ particles, and it increased further in co-cultures. Analysis of the co-localization of CD18 and CD11b integrins with the tetraspanin CD81 revealed no evident variations across the different culture conditions. Notably, while both markers remained stable, CD11b exhibited a higher baseline expression level compared to CD18. Evaluation of CD63-captured EVs highlighted a marked expression of CD18 within neutrophil populations; however, this enrichment was notably absent in co-culture settings. In contrast, CD11b levels showed no evident fluctuations under the same conditions. Similarly, EVs captured via CD9 demonstrated a robust expression of CD18 in neutrophil monocultures that was not maintained in co-cultures, while CD11b expression remained largely unchanged. This pattern suggests that CD18 recruitment to tetraspanin-positive EV subsets is sensitive to the cellular microenvironment, while CD11b exhibits a more constitutive distribution. In this descriptive setting, EV profiles appeared to differ according to cellular origin, activation state and platelet–neutrophil interaction (**Supplementary Figure S2**), suggesting a context-dependent organization of integrin-positive vesicle subsets. The quantitative shift in these markers is compatible with a dynamic interaction between the two cell types during vesicle shedding.

**Figure 7.**
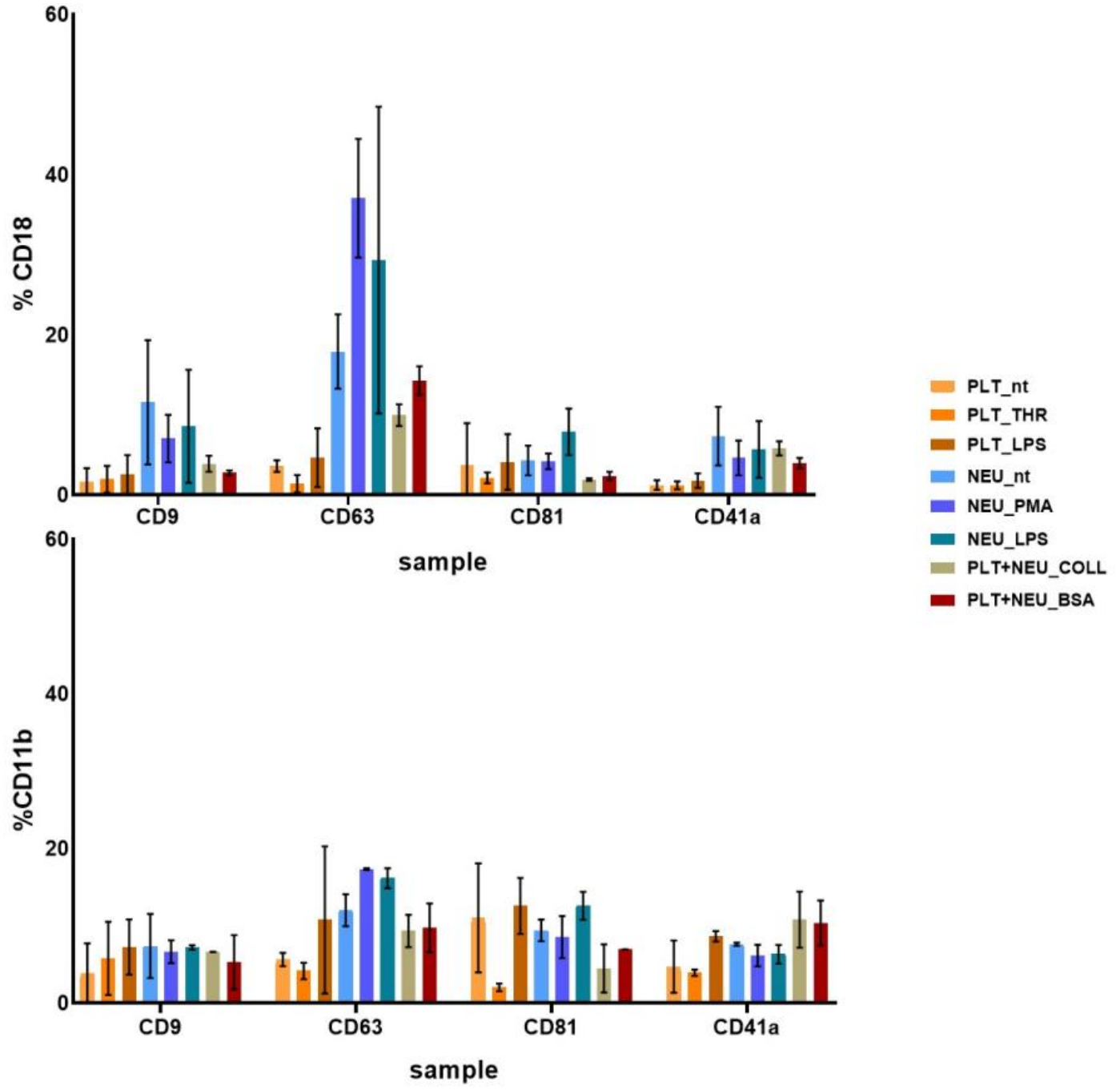
Bar plots of *in vitro* CD18 and CD11b profile. Mean CD18-positive and CD11b-positive particles across capture probes and experimental conditions. CD63-captured/CD18-positive particles were highest in PMA- and LPS-stimulated neutrophils, supporting a neutrophil activation-related CD18-positive EV signal.

### Exploratory integrin co-localization differences in peritoneal EVs

To investigate these interactions at the vesicular level, we employed SP-IRIS combined with antibody-based capture and immunofluorescence labeling. By quantifying the surface expression of CD41a, CD18, and CD11b, we obtained a capture-resolved description of CD41a-, CD11b- and CD18-bearing EV populations, which represent candidate platelet- and neutrophil-associated subsets, in both control peritoneal fluids and samples from patients with endometriosis. This high-resolution approach revealed distinct, and in some cases potentially hybrid, EV subpopulations, providing a hypothesis-generating view of neutrophil-platelet crosstalk within the peritoneal inflammatory environment.

The clinical dataset included 12 controls and 12 endometriosis samples, with 28 features available for every sample. The CD18 single-positive class on CD41a capture was higher in endometriosis than in controls (14.27 ± 9.30% vs. 7.61 ± 3.90%; mean ± sample SD). Medians were 13.18% and 7.49%, respectively. The mean difference was +6.65 percentage points (bootstrap 95% CI, 1.38 to 12.28), with Hedges’ g = 0.901, Cliff’s δ = 0.431 and nominal Welch p = 0.0376.

On CD63 capture, lower percentages in endometriosis were observed for the CD18/CD11b double-positive class (0.17% vs. 0.43%; mean difference, −0.255 percentage points [bootstrap 95% CI, −0.479 to −0.042]; g = −0.900; δ = −0.486; Welch p = 0.0356), the CD81/CD11b double-positive class (0.95% vs. 1.63%; difference, −0.680 [−1.256 to −0.092]; g = −0.890; δ = −0.458; p = 0.0362), and the CD11b single-positive class (1.39% vs. 7.42%; difference, −6.038 [−11.636 to −1.251]; g = −0.887; δ = −0.417; p = 0.0453). Controls showed greater dispersion in the CD11b single-positive class (control median 3.42%, range 0.35–27.31%; endometriosis median 1.28%, range 0.25–3.50%). Complete group descriptive statistics and test results are reported in **Supplementary Tables S1** and **S2**.

The four classes shown in **Figures 8** and **9** were selected after inspection of the full set of 28 features: they were the only ones with nominal Welch p < 0.05 (the same four also had permutation p < 0.05). Permutation tests provided concordant nominal results (p = 0.0183–0.0347), whereas Wilcoxon rank-sum results were less consistent: only the CD18/CD11b class on CD63 capture had p < 0.05 (p = 0.0459), and the other three ranged from 0.0606 to 0.0885. None of the 28 features retained significance after global Benjamini–Hochberg correction; the four selected classes had Welch q = 0.3171 and permutation q = 0.2429. **Figure 8** shows the sample-level distributions of the four classes and **Figure 9** plots Hedges’ g against nominal permutation significance for all 28 features; because the four classes are related components of capture-specific percentage profiles, they were not regarded as independent biological replications. **Figures 8** and **9** therefore summarize an exploratory, capture-dependent pattern. This description refers only to these four fluorescence classes, which were identified post hoc and are compositional (the seven class percentages sum to 100% within each sample and capture). The CD11b single-positive class on CD63 capture showed high dispersion among controls (up to 27.3% for the CD11b single-positive class), and Wilcoxon p-values exceeded 0.05 for three of the four classes. These findings therefore do not establish a coordinated phenotype or a global change in marker-total positivity.

**Figure 8.**
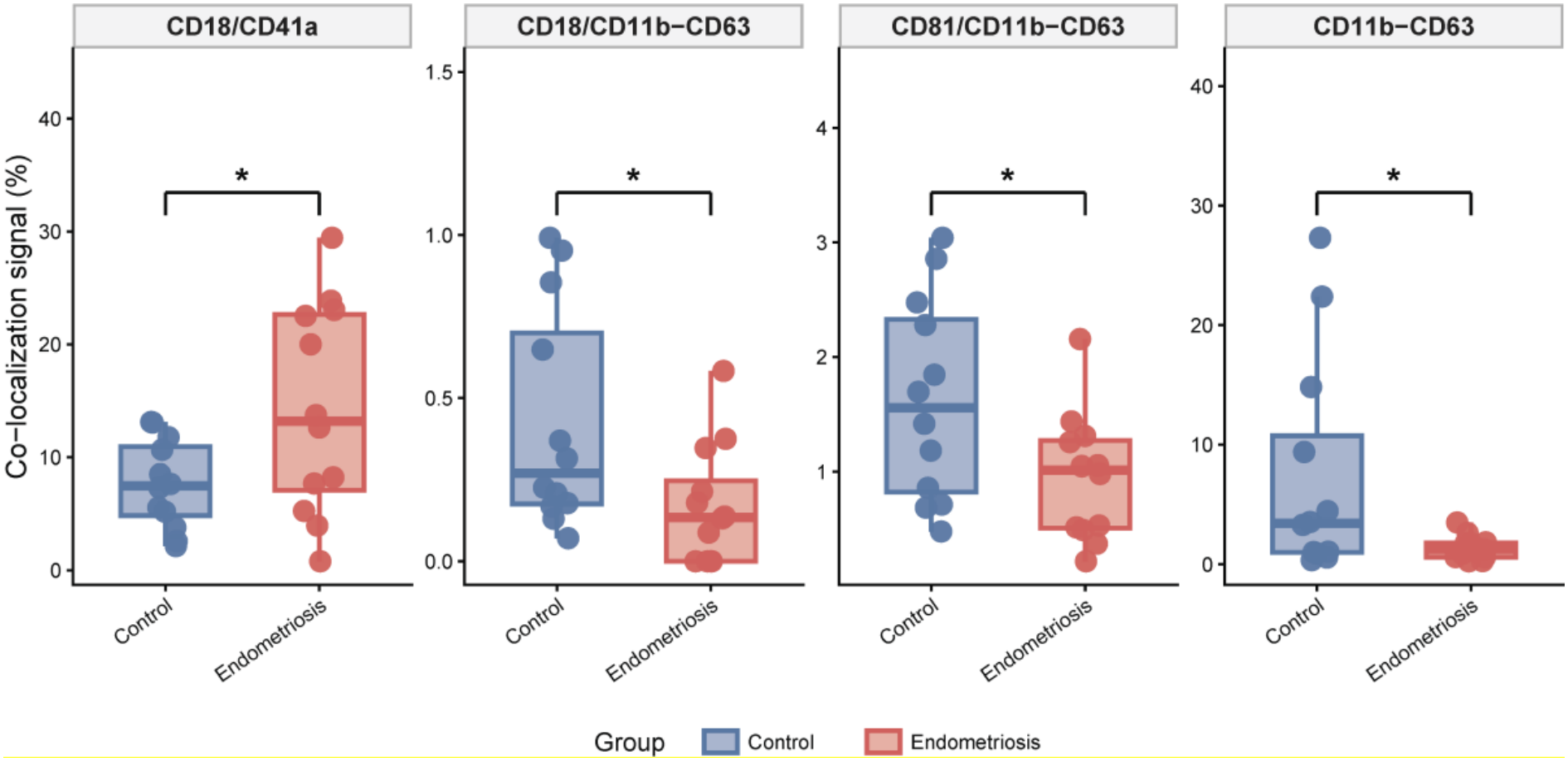
Selected CD18/CD11b-associated co-localization classes in peritoneal fluid EVs. Boxplots showing sample-level SP-IRIS percentages for the four fluorescence classes with nominal Welch p < 0.05 among the 28 tested features (12 controls and 12 endometriosis samples). Each point is one biological sample. Compared with controls, endometriosis samples showed a higher CD18 single-positive class on CD41a capture and lower CD18/CD11b and CD81/CD11b double-positive classes and the CD11b single-positive class on CD63 capture, an exploratory pattern described as CD18-high (CD41a capture) and CD11b-low (CD63 capture). Classes were selected post hoc and are compositional (the seven classes sum to 100% within each sample and capture). Annotations refer to nominal, unadjusted permutation p-values (* p < 0.05). No feature met global Benjamini–Hochberg q < 0.05.

**Figure 9.**
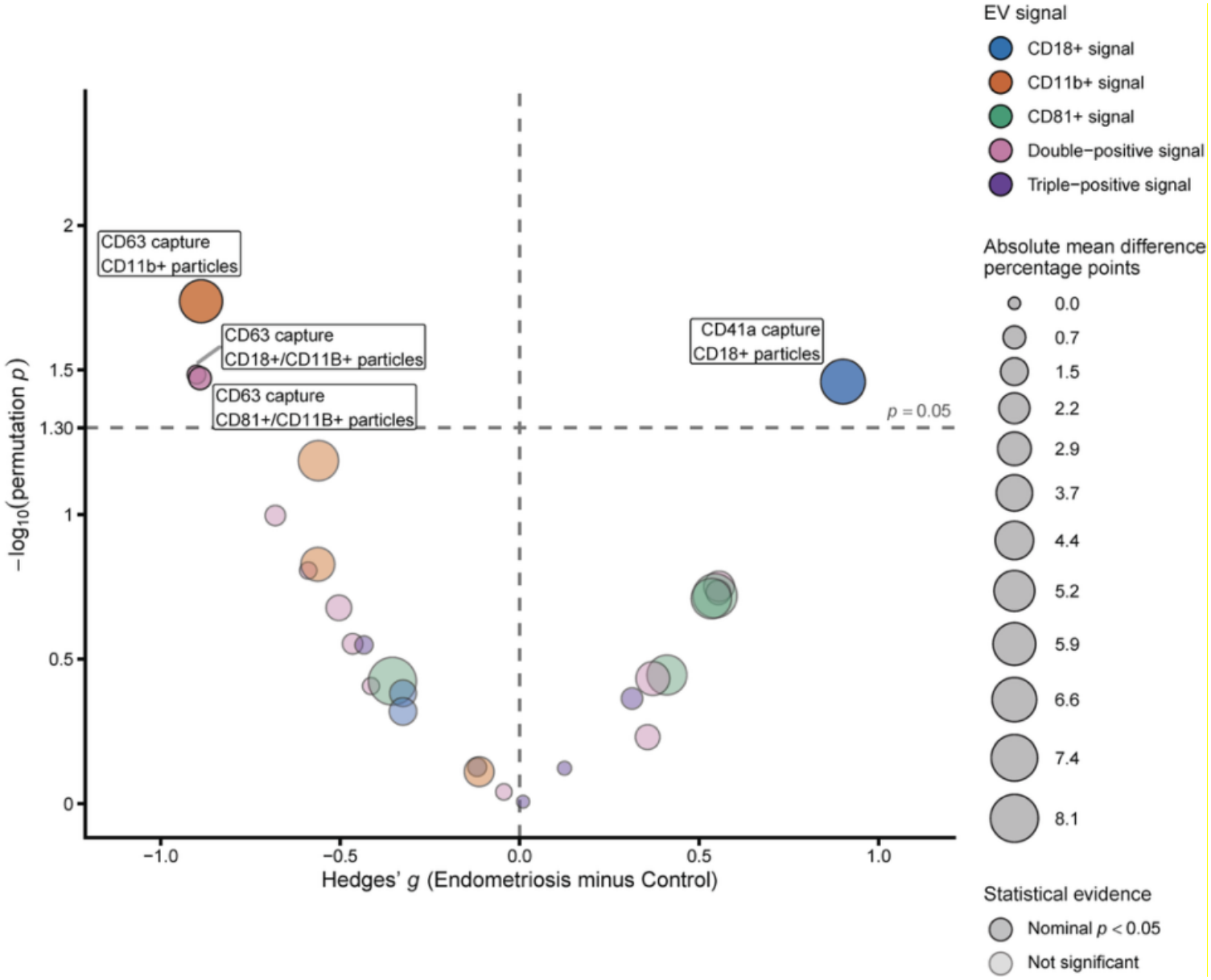
Effect-size volcano plot of endometriosis EV features. Volcano plot showing Hedges’ g and −log10 permutation p-values across SP-IRIS EV co-localization variables. Bubble size reflects the absolute mean difference between endometriosis and controls. The four labeled classes showed higher CD18 single-positive percentages on CD41a capture and lower CD11b-containing class percentages on CD63 capture. These post hoc comparisons are exploratory; none of the 28 features retained significance after global Benjamini–Hochberg correction.

## Discussion

Our study builds on prior evidence that EVs in the peritoneal fluid of women with endometriosis carry signatures of neutrophil and platelet activation (16). Extending these observations, we first asked whether neutrophils and platelets are in contact within endometriotic lesions, and whether the MAC-1 integrin (CD11b/CD18) could be used to follow this interaction at the vesicle level. Multiplex analyses *in situ* showed CD11b+ and CD18+ neutrophils frequently in close proximity to CD61+ platelet elements, forming discrete multicellular clusters preferentially localized within stromal and perivascular niches. The close apposition of PSGL-1 and P-selectin further supports active adhesive interactions. These findings are in line with the central role of MAC-1 in neutrophil–platelet interplay: MAC-1 binds platelet glycoprotein Ibα and fibrinogen bound to αIIbβ3 (23, 24) and mediates the tethering of activated platelets and platelet-derived microparticles to neutrophils (31).

The same integrin is also part of the EV machinery. Its clustering is required for the biogenesis of pro-inflammatory neutrophil EVs (26, 27), it is exposed on EVs from activated neutrophils (29), and the uptake of neutrophil EVs by platelets, which shuttles arachidonic acid and sustains neutrophil recruitment, is Mac-1-dependent (18). Neutrophil EVs, in turn, increase CD11b/CD18 expression in recipient neutrophils (30). MAC-1 thus links cell-cell contacts and vesicle exchange, which supports the choice of CD11b and CD18, together with the platelet integrin CD41a, as markers for single-vesicle profiling of peritoneal fluid EVs. Because CD18 is shared by all β2 integrins whereas CD11b specifically identifies MAC-1, the two subunits were analyzed separately. As MAC-1 is also expressed by other myeloid cells, a neutrophil origin of CD11b-positive vesicles is plausible given the tissue findings but cannot be assumed. While previous studies have primarily focused on vesicle-mediated communication, our data suggest that this neutrophil–platelet axis is also structurally organized at the tissue level, pointing to a continuum between EV-mediated signaling and direct cell–cell interactions. The identification of spatially confined immune clusters is consistent with the concept of endometriotic lesions as highly organized inflammatory niches, sustained by feed-forward immune activation loops, including complement-mediated pathways (45). The preferential localization of neutrophil–platelet aggregates within perivascular regions supports the hypothesis that vascular interfaces act as critical hubs for immune cell recruitment and activation. This is further supported by studies demonstrating heterogeneous expression of tissue markers and microenvironmental organization within endometriotic lesions (46).

At the vesicular level, the nominal clinical pattern involved a higher CD18 single-positive class on CD41a capture and lower CD11b-containing classes on CD63 capture. The tetraspanin expression pattern observed in our isolated EV populations mirrors that reported by Holcar et al. (47) in human plasma, where EVs are predominantly of platelet origin. Consistent with this, our *in vitro* data show robust expression of CD9 and CD63 on platelet-derived EVs, whereas CD81 is markedly underrepresented. This supports CD9 and CD63—but not CD81—as informative, although not exclusive, indicators of platelet contribution in clinical samples. Profiling of peritoneal fluid EVs has also indicated platelet sources (CD41, CD61, PF4) (16). Platelet–neutrophil co-cultures yielded elevated particle counts on CD41a and CD9 capture probes, particularly following collagen stimulation, consistent with enhanced EV release during platelet activation and platelet–neutrophil interaction. In contrast, neutrophil stimulation with PMA or LPS preferentially generated CD63^+^/CD18^+^ EV populations, linking neutrophil activation and degranulation to the production of CD18^+^ vesicles. In peritoneal fluid, the lower percentages of CD11b-containing classes might be consistent with activation-induced proteolytic shedding of this integrin subunit, a process known to facilitate neutrophil transmigration (48).

Biologically, the exploratory pattern is informative although not conclusive. Enrichment of CD18-bearing particles among CD41a-captured vesicles is the type of hybrid population expected if leukocyte-derived membrane is co-released with, or transferred to, platelet-derived vesicles. This hypothesis, together with the possible shedding of CD11b described above, motivates prospectively defined, adequately powered validation, ideally with neutrophil-specific markers and paired fluid–tissue samples.

Methodologically, three points deserve mention. First, co-localization of an integrin pair (CD11b/CD18) with a platelet integrin (CD41a) on the same particle is a narrower readout than either marker alone, but it is capture-dependent: the same fluorescence class has a different meaning on CD41a, CD63, CD9 or CD81 capture, and results are therefore reported per capture probe. Second, analysis at the biological-sample level, rather than at the particle or spot level, avoids pseudo-replication. Third, *in vitro* reference conditions with defined cellular sources allow the markers to be benchmarked before application to peritoneal fluid. The clinical statistical findings require cautious interpretation. As an exploratory pilot study (12 samples per group) aimed at verifying the workflow, the nominal p-values are descriptive. The four candidate classes were selected post hoc, and none of the 28 features retained significance after global Benjamini–Hochberg adjustment. Pointwise bootstrap confidence intervals do not account for multiple testing or feature selection.

## Conclusions

In conclusion, tissue analyses showed neutrophil–platelet clusters, with CD11b+/CD18+ neutrophils in close proximity to CD61+ platelets, in perivascular stromal niches of endometriotic lesions, which motivated the choice of CD11b and CD18 as candidate markers for single-vesicle profiling of peritoneal fluid. This profiling showed nominal differences in selected capture-dependent EV co-localization classes in endometriosis, summarized as an exploratory CD18-high/CD11b-low pattern in this pilot sample. A direct link between the vesicular pattern and the tissue clusters remains to be demonstrated. Validation in larger, well-stratified cohorts, with prospectively specified features, neutrophil-specific markers and paired fluid–tissue samples, is needed before any diagnostic or monitoring application can be considered. The study also provides a documented single-vesicle workflow that can be applied to prospectively designed validation cohorts.

## Authors’ contributions

S. Biffi conceived and designed the research and supervised the study; M. Pirotta, P. Gagni, and L. Sola performed the SP-IRIS experiments and NTA analysis; R. Di Florio and S. Rustichelli performed the in vitro experiments on isolated and co-cultured neutrophils and platelets; F. Valle and M. Brucale performed the AFM analysis and characterization; B. Belmonte, V. Cancila, and S. Merighi performed the histological, immunohistochemical, and immunofluorescence analyses of the endometriotic lesions; G. Di Lorenzo, F. Romano and G. Ricci recruited the patients and provided the peritoneal fluid samples; T. D’Anna performed the statistical analysis of the SP-IRIS data; R. Di Florio, M. Pirotta, P. Gagni, L. Sola, T. D’Anna, B. Belmonte, F. Valle and M. Brucale and S. Biffi analyzed and interpreted the data; S. Biffi acquired funding and wrote the first draft of the manuscript. All authors were involved in drafting and revising the manuscript and approved the final version.

## Ethics declarations

### Consent for publication

Not applicable.

### Competing interests

The authors declare no competing interests.

### Funding

This work was supported by the Italian Ministry of Health, through the contribution given to the Institute for Maternal and Child Health IRCCS Burlo Garofolo, Trieste – Italy.

### Data availability

The datasets generated and/or analyzed during the current study are available in the Zenodo repository, accessible via the following link: 10.5281/zenodo.25488273.

## Acknowledgments

The authors acknowledge the use of BioRender for creation of the graphical abstract, Biffi, S. (2026) https://BioRender.com/m2km8uf. The authors used Claude Opus 5.5 (Anthropic, accessed December 2026) solely for English language editing, grammar correction, and improving the readability of the manuscript. The tool was not used to generate scientific content, analyze data, or interpret results. All AI-assisted edits were carefully reviewed and revised by the authors, who take full responsibility for the content of this publication.

## Notes

### Competing Interest Statement

The authors have declared no competing interest.

## References

1. Taylor, H. S., Kotlyar, A. M., and Flores, V. A. (2021) Endometriosis is a chronic systemic disease: clinical challenges and novel innovations. Lancet 397, 839–852

2. Wang, X., Jia, Y., Li, D., Guo, X., Zhou, Z., Qi, M., Wang, G., and Wang, F. (2023) The Abundance and Function of Neutrophils in the Endometriosis Systemic and Pelvic Microenvironment. Mediators Inflamm. 2023, 1481489

3. Giudice, L. C. and Kao, L. C. (2004) Endometriosis. Lancet 364, 1789–1799

4. Zondervan, K. T., Becker, C. M., Koga, K., Missmer, S. A., Taylor, R. N., and Viganò, P. (2018) Endometriosis. Nat. Rev. Dis. Primers 4, 9

5. Soroczynska, K., Zareba, L., Dlugolecka, M., and Czystowska-Kuzmicz, M. (2022) Immunosuppressive Extracellular Vesicles as a Linking Factor in the Development of Tumor and Endometriotic Lesions in the Gynecologic Tract. Cells 11, 1483

6. Schjenken, J. E., Panir, K., Robertson, S. A., and Hull, M. L. (2019) Exosome-mediated intracellular signalling impacts the development of endometriosis—new avenues for endometriosis research. Mol. Hum. Reprod. 25, 2–4

7. Sztyler-Krąkowska, M. and Wąsowicz, A. (2026) Clinical Implications of Extracellular Vesicles in Endometriosis: A Systematic Review. Gynecol. Minim. Invasive Ther. 15, 65–74

8. Yáñez-Mó, M., Siljander, P. R. -M., Andreu, Z., Bedina Zavec, A., Borràs, F. E., Buzas, E. I., Buzas, K., Casal, E., Cappello, F., Carvalho, J., Colás, E., Cordeiro-da Silva, A., Fais, S., Falcon-Perez, J. M., Ghobrial, I. M., Giebel, B., Gimona, M., Graner, M., Gursel, I., Gursel, M., Heegaard, N. H. H., Hendrix, A., Kierulf, P., Kokubun, K., Kosanovic, M., Kralj-Iglic, V., Krämer-Albers, E., Laitinen, S., Lässer, C., Lener, T., Ligeti, E., Linē, A., Lipps, G., Llorente, A., Lötvall, J., Manček-Keber, M., Marcilla, A., Mittelbrunn, M., Nazarenko, I., Nolte-‘t Hoen, E. N. M., Nyman, T. A., O’Driscoll, L., Olivan, M., Oliveira, C., Pállinger, É., Del Portillo, H. A., Reventós, J., Rigau, M., Rohde, E., Sammar, M., Sánchez-Madrid, F., Santarém, N., Schallmoser, K., Stampe Ostenfeld, M., Stoorvogel, W., Stukelj, R., Van Der Grein, S. G., Helena Vasconcelos, M., Wauben, M. H. M., and De Wever, O. (2015) Biological properties of extracellular vesicles and their physiological functions. J. Extracell. Vesicles 4, 27066

9. Li, J., Kim, K., Barazia, A., Tseng, A., and Cho, J. (2015) Platelet–neutrophil interactions under thromboinflammatory conditions. Cell. Mol. Life Sci. 72, 2627–2643

10. Xu, X., Wu, Y., Xu, S., Yin, Y., Ageno, W., De Stefano, V., Zhao, Q., and Qi, X. (2022) Clinical significance of neutrophil extracellular traps biomarkers in thrombosis. Thromb. J. 20, 63

11. Sharma, S., Tyagi, T., and Antoniak, S. (2022) Platelet in thrombo-inflammation: Unraveling new therapeutic targets. Front. Immunol. 13, 1039843

12. Xiao, F., Liu, X., and Guo, S.-W. (2020) Platelets and Regulatory T Cells May Induce a Type 2 Immunity That Is Conducive to the Progression and Fibrogenesis of Endometriosis. Front. Immunol. 11, 610963

13. Qi, Q., Liu, X., Zhang, Q., and Guo, S.-W. (2020) Platelets induce increased estrogen production through NF-țB and TGF-β1 signaling pathways in endometriotic stromal cells. Sci. Rep. 10, 1281

14. Wilson, T. R., Peterson, K. R., Morris, S. A., Kuhnell, D., Kasper, S., and Burns, K. A. (2025) Neutrophils initiate proinflammatory immune responses in early endometriosis lesion development. JCI Insight 10, e186133

15. Blanch-Ruiz, M. A., Ortega-Luna, R., Martínez-Cuesta, M. Á., and Álvarez, Á. (2021) The Neutrophil Secretome as a Crucial Link between Inflammation and Thrombosis. Int. J. Mol. Sci. **22**, 4170

16. Bortot, B., Di Florio, R., Merighi, S., Peacock, B., Lees, R., Valle, F., Brucale, M., Mangogna, A., Di Lorenzo, G., Romano, F., Zito, G., Zanconati, F., Ricci, G., Cancila, V., Belmonte, B., and Biffi, S. (2024) Platelets as key cells in endometriosis patients: Insights from small extracellular vesicles in peritoneal fluid and endometriotic lesions analysis. FASEB J. 38, e70267

17. Holmes, J. P., Zutautas, K. B., Sisnett, D. J., Hayati, D., Bougie, O., Lessey, B. A., and Tayade, C. (2026) Endometriosis patient-derived small extracellular vesicles carry unique immune, proteomic and lipidomic signatures associated with mild and severe endometriosis. bioRxiv 10.64898/2026.08.13.744471

18. Rossaint, J., Kühne, K., Skupski, J., Van Aken, H., Looney, M. R., Hidalgo, A., and Zarbock, A. (2016) Directed transport of neutrophil-derived extracellular vesicles enables platelet-mediated innate immune response. Nat. Commun. 7, 13464

19. Mosso-Pani, M. A., Barreda, D., and Salazar, M. I. (2025) Dynamic regulation of neutrophil immunometabolism by platelet-derived metabolites. Front. Immunol. 16, 1542438

20. Eustes, A. S. and Dayal, S. (2022) The Role of Platelet-Derived Extracellular Vesicles in Immune-Mediated Thrombosis. Int. J. Mol. Sci. **23**, 7837

21. Zhu, J., Wu, F., Li, C., Mao, J., Wang, Y., Zhou, X., Xie, H., and Wen, C. (2023) Application of Single Extracellular Vesicle Analysis Techniques. Int. J. Nanomedicine 18, 5365–5376

22. De Sousa, K. P., Rossi, I., Abdullahi, M., Ramirez, M. I., Stratton, D., and Inal, J. M. (2023) Isolation and characterization of extracellular vesicles and future directions in diagnosis and therapy. WIREs Nanomedicine Nanobiotechnology 15, e1835

23. Simon, D. I., Chen, Z., Xu, H., Li, C. Q., Dong, J., McIntire, L. V., Ballantyne, C. M., Zhang, L., Furman, M. I., Berndt, M. C., and López, J. A. (2000) Platelet Glycoprotein Ibα Is a Counterreceptor for the Leukocyte Integrin Mac-1 (Cd11b/Cd18). J. Exp. Med. 192, 193–204

24. Wang, Y., Gao, H., Shi, C., Erhardt, P. W., Pavlovsky, A., Soloviev, D. A., Bledzka, K., Ustinov, V., Zhu, L., Qin, J., Munday, A. D., Lopez, J., Plow, E., and Simon, D. I. (2017) Leukocyte integrin Mac-1 regulates thrombosis via interaction with platelet GPIbα. Nat. Commun. 8, 15559

25. Ley, K., Laudanna, C., Cybulsky, M. I., and Nourshargh, S. (2007) Getting to the site of inflammation: the leukocyte adhesion cascade updated. Nat. Rev. Immunol. 7, 678–689

26. Szeifert, V., Kolonics, F., Bartos, B., Khamari, D., Vági, P., Barna, L., Ligeti, E., and Lőrincz, Á. M. (2021) Mac-1 Receptor Clustering Initiates Production of Pro-Inflammatory, Antibacterial Extracellular Vesicles From Neutrophils. Front. Immunol. 12, 671995

27. Lőrincz, Á. M., Szeifert, V., Bartos, B., Szombath, D., Mócsai, A., and Ligeti, E. (2019) Different Calcium and Src Family Kinase Signaling in Mac-1 Dependent Phagocytosis and Extracellular Vesicle Generation. Front. Immunol. 10, 2942

28. Lőrincz, Á. M., Bartos, B., Szombath, D., Szeifert, V., Timár, C. I., Turiák, L., Drahos, L., Kittel, Á., Veres, D. S., Kolonics, F., Mócsai, A., and Ligeti, E. (2020) Role of Mac-1 integrin in generation of extracellular vesicles with antibacterial capacity from neutrophilic granulocytes. J. Extracell. Vesicles 9, 1698889

29. Genschmer, K. R., Russell, D. W., Lal, C., Szul, T., Bratcher, P. E., Noerager, B. D., Abdul Roda, M., Xu, X., Rezonzew, G., Viera, L., Dobosh, B. S., Margaroli, C., Abdalla, T. H., King, R. W., McNicholas, C. M., Wells, J. M., Dransfield, M. T., Tirouvanziam, R., Gaggar, A., and Blalock, J. E. (2019) Activated PMN Exosomes: Pathogenic Entities Causing Matrix Destruction and Disease in the Lung. Cell 176, 113–126.e15

30. Amjadi, M. F., Avner, B. S., Greenlee-Wacker, M. C., Horswill, A. R., and Nauseef, W. M. (2021) Neutrophil-derived extracellular vesicles modulate the phenotype of naïve human neutrophils. J. Leukoc. Biol. 110, 917–925

31. Hamad, O. A., Mitroulis, I., Fromell, K., Kozarcanin, H., Chavakis, T., Ricklin, D., Lambris, J. D., Ekdahl, K. N., and Nilsson, B. (2015) Contact activation of C3 enables tethering between activated platelets and polymorphonuclear leukocytes via CD11b/CD18. Thromb. Haemost. 114, 1207–1217

32. Bennett, J. S. (2005) Structure and function of the platelet integrin αIIbβ3. J. Clin. Invest. 115, 3363–3369

33. Kuravi, S. J., Harrison, P., Rainger, G. E., and Nash, G. B. (2019) Ability of Platelet-Derived Extracellular Vesicles to Promote Neutrophil-Endothelial Cell Interactions. Inflammation 42, 290–305

34. Rustichelli, S., Lanni, C., Zarà, M., Guidetti, G. F., Torti, M., and Canobbio, I. (2024) Curcumin Modulates Platelet Activation and ROS Production Induced by Amyloid Peptides: New Perspectives in Attenuating Prothrombotic Risk in Alzheimer’s Disease Patients. Nutrients 16, 4419

35. Revenstorff, J., Ludwig, N., Hilger, A., Mersmann, S., Lehmann, M., Grenzheuser, J. C., Kardell, M., Bone, J., Kötting, N. M., Marx, N. C., Roth, J., Vogl, T., and Rossaint, J. (2022) Role of S100A8/A9 in Platelet–Neutrophil Complex Formation during Acute Inflammation. Cells 11, 3944

36. Ilton, M. K., Taylor, M. L., Misso, N. L. A., Thompson, P. J., and Hung, J. (1998) Neutrophil Cathepsin G Modulates Platelet P-Selectin Expression and Inhibits P-Selectin-Mediated Platelet-Neutrophil Adhesion. Clin. Sci. 94, 437–445

37. Bortot, B., Mangogna, A., Peacock, B., Lees, R., Valle, F., Brucale, M., Tassinari, S., Romano, F., Ricci, G., and Biffi, S. (2022) Platelet Activation in Ovarian Cancer Ascites: Assessment of GPIIb/IIIa and PF4 in Small Extracellular Vesicles by Nano-Flow Cytometry Analysis. Cancers 14, 4100

38. Welsh, J. A., Goberdhan, D. C. I., O’Driscoll, L., Buzas, E. I., Blenkiron, C., Bussolati, B., Cai, H., Di Vizio, D., Driedonks, T. A. P., Erdbrügger, U., Falcon-Perez, J. M., Fu, Q., Hill, A. F., Lenassi, M., Lim, S. K., Mahoney, M. G., Mohanty, S., Möller, A., Nieuwland, R., Ochiya, T., Sahoo, S., Torrecilhas, A. C., Zheng, L., Zijlstra, A., Abuelreich, S., Bagabas, R., Bergese, P., Bridges, E. M., Brucale, M., Burger, D., Carney, R. P., Cocucci, E., Crescitelli, R., Hanser, E., Harris, A. L., Haughey, N. J., Hendrix, A., Ivanov, A. R., Jovanovic-Talisman, T., Kruh-Garcia, N. A., Ku’ulei-Lyn Faustino, V., Kyburz, D., Lässer, C., Lennon, K. M., Lötvall, J., Maddox, A. L., Martens-Uzunova, E. S., Mizenko, R. R., Newman, L. A., Ridolfi, A., Rohde, E., Rojalin, T., Rowland, A., Saftics, A., Sandau, U. S., Saugstad, J. A., Shekari, F., Swift, S., Ter-Ovanesyan, D., Tosar, J. P., Useckaite, Z., Valle, F., Varga, Z., Van Der Pol, E., Van Herwijnen, M. J. C., Wauben, M. H. M., Wehman, A. M., Williams, S., Zendrini, A., Zimmerman, A. J., MISEV Consortium, Théry, C., and Witwer, K. W. (2024) Minimal information for studies of extracellular vesicles (MISEV2023): From basic to advanced approaches. J. Extracell. Vesicles **13**, e12404

39. Ridolfi, A., Conti, L., Brucale, M., Frigerio, R., Cardellini, J., Musicò, A., Romano, M., Zendrini, A., Polito, L., Bergamaschi, G., Gori, A., Montis, C., Panella, S., Barile, L., Berti, D., Radeghieri, A., Bergese, P., Cretich, M., and Valle, F. (2023) Particle profiling of EV-lipoprotein mixtures by AFM nanomechanical imaging. J. Extracell. Vesicles 12, e12349

40. Nečas, D. and Klapetek, P. (2012) Gwyddion: an open-source software for SPM data analysis. Open Phys. 10, 181–188

41. Conti, L., Ridolfi, A., Borup, A., Van Herwijnen, M. J. C., Nejsum, P., Wauben, M. H. M., Albonetti, C., Valle, F., and Brucale, M. (2026) Exploring poly-L-lysine-based particle capture for atomic force microscopy studies of extracellular vesicles. J. Microsc. 302, 100–110

42. Ridolfi, A., Brucale, M., Montis, C., Caselli, L., Paolini, L., Borup, A., Boysen, A. T., Loria, F., Van Herwijnen, M. J. C., Kleinjan, M., Nejsum, P., Zarovni, N., Wauben, M. H. M., Berti, D., Bergese, P., and Valle, F. (2020) AFM-Based High-Throughput Nanomechanical Screening of Single Extracellular Vesicles. Anal. Chem. 92, 10274–10282

43. Van Der Pol, E., Böing, A. N., Harrison, P., Sturk, A., and Nieuwland, R. (2012) Classification, Functions, and Clinical Relevance of Extracellular Vesicles. Pharmacol. Rev. 64, 676–705

44. Varga, Z., Fehér, B., Kitka, D., Wacha, A., Bóta, A., Berényi, S., Pipich, V., and Fraikin, J.-L. (2020) Size Measurement of Extracellular Vesicles and Synthetic Liposomes: The Impact of the Hydration Shell and the Protein Corona. Colloids Surf. B Biointerfaces 192, 111053

45. Agostinis, C., Zorzet, S., Balduit, A., Zito, G., Mangogna, A., Macor, P., Romano, F., Toffoli, M., Belmonte, B., Morello, G., Martorana, A., Borelli, V., Ricci, G., Kishore, U., and Bulla, R. (2021) The Inflammatory Feed-Forward Loop Triggered by the Complement Component C3 as a Potential Target in Endometriosis. Front. Immunol. 12, 693118

46. Belmonte, B., Di Lorenzo, G., Mangogna, A., Bortot, B., Bertolazzi, G., Sammataro, S., Merighi, S., Martorana, A., Zito, G., Romano, F., Giorgiutti, A., Bottin, C., Zanconati, F., Romano, A., Ricci, G., and Biffi, S. (2024) PARP-1, EpCAM, and FRa as potential targets for intraoperative detection and delineation of endometriosis: a quantitative tissue expression analysis. Reprod. Biol. Endocrinol. 22, 92

47. Holcar, M., Marić, I., Tertel, T., Goričar, K., Čegovnik Primožič, U., Černe, D., Giebel, B., and Lenassi, M. (2025) Comprehensive Phenotyping of Extracellular Vesicles in Plasma of Healthy Humans – Insights Into Cellular Origin and Biological Variation. J. Extracell. Vesicles 14, e70039

48. Zen, K., Guo, Y.-L., Li, L.-M., Bian, Z., Zhang, C.-Y., and Liu, Y. (2011) Cleavage of the CD11b extracellular domain by the leukocyte serprocidins is critical for neutrophil detachment during chemotaxis. Blood 117, 4885–4894

