## Supporting Information for "Neutrophil-platelet clusters in endometriotic lesions and integrin-defined extracellular vesicle subpopulations in peritoneal fluid: a pilot study"

#### Table S1a Descriptive statistics on CD41a capture

The analytical dataset comprises 12 control and 12 endometriosis samples. All 24 exported samples were included in statistical processing. There were no missing values or zero-variance features. The two source files contributed 4 controls and 4 cases, and 8 controls and 8 cases, respectively.

Values are percentages in the seven exported fluorescence classes, which sum to 100% within each sample and capture. Single-, double- and triple-positive refer to the three fluorescent detectors (CD18, CD81 and CD11b); capture is specified separately. SD is the sample standard deviation ($n-1$ divisor). IQR is Q3−Q1, using R default quantiles.

| Fluorescence class | Group | n | Mean | SD | Median | IQR | Minimum | Maximum |
| --- | --- | --- | --- | --- | --- | --- | --- | --- |
| CD18 | Control | 12 | 7.614 | 3.899 | 7.485 | 6.089 | 2.149 | 13.115 |
| CD18 | Endometriosis | 12 | 14.266 | 9.301 | 13.176 | 15.569 | 0.800 | 29.441 |
| CD81 | Control | 12 | 63.149 | 19.536 | 68.479 | 33.663 | 25.163 | 87.303 |
| CD81 | Endometriosis | 12 | 55.089 | 24.130 | 52.016 | 38.600 | 23.423 | 92.267 |
| CD11b | Control | 12 | 19.584 | 17.781 | 12.058 | 18.700 | 1.839 | 56.863 |
| CD11b | Endometriosis | 12 | 17.602 | 16.098 | 10.833 | 19.598 | 1.316 | 47.748 |
| CD18/CD81 | Control | 12 | 5.020 | 8.335 | 1.868 | 4.334 | 0.000 | 30.499 |
| CD18/CD81 | Endometriosis | 12 | 8.007 | 7.175 | 5.982 | 10.086 | 0.000 | 22.222 |
| CD18/CD11b | Control | 12 | 0.608 | 0.698 | 0.499 | 0.708 | 0.000 | 1.961 |
| CD18/CD11b | Endometriosis | 12 | 1.604 | 3.755 | 0.295 | 0.822 | 0.000 | 13.333 |
| CD81/CD11b | Control | 12 | 3.215 | 2.508 | 2.583 | 3.674 | 0.000 | 6.972 |
| CD81/CD11b | Endometriosis | 12 | 2.086 | 1.756 | 1.419 | 1.855 | 0.000 | 6.154 |
| CD18/CD81/CD11b | Control | 12 | 0.810 | 1.498 | 0.357 | 0.763 | 0.000 | 5.376 |
| CD18/CD81/CD11b | Endometriosis | 12 | 1.346 | 1.794 | 0.480 | 2.259 | 0.000 | 5.385 |

Each row describes biological samples. The fluorescence-class labels reproduce the exported categories; they do not denote totals obtained by adding every category containing a given marker. Technical replicates and particles are not separate statistical observations.

### Table S1b Descriptive statistics on CD63 capture

Values are percentages in the seven exported fluorescence classes, which sum to 100% within each sample and capture. Single-, double- and triple-positive refer to the three fluorescent detectors (CD18, CD81 and CD11b); capture is specified separately. SD is the sample standard deviation ($n-1$ divisor). IQR is Q3−Q1, using R default quantiles.

| Fluorescence class | Group | n | Mean | SD | Median | IQR | Minimum | Maximum |
| --- | --- | --- | --- | --- | --- | --- | --- | --- |
| CD18 | Control | 12 | 5.098 | 5.314 | 3.303 | 3.822 | 1.202 | 20.664 |
| CD18 | Endometriosis | 12 | 3.616 | 3.242 | 2.364 | 1.514 | 1.147 | 10.670 |
| CD81 | Control | 12 | 80.078 | 14.114 | 83.481 | 11.841 | 45.018 | 92.814 |
| CD81 | Endometriosis | 12 | 86.633 | 8.451 | 88.855 | 7.858 | 67.203 | 96.150 |
| CD11b | Control | 12 | 7.425 | 9.240 | 3.421 | 9.738 | 0.349 | 27.306 |
| CD11b | Endometriosis | 12 | 1.387 | 0.979 | 1.277 | 1.192 | 0.252 | 3.501 |
| CD18/CD81 | Control | 12 | 4.619 | 2.401 | 3.675 | 2.014 | 1.426 | 10.194 |
| CD18/CD81 | Endometriosis | 12 | 6.738 | 4.625 | 5.075 | 5.657 | 1.711 | 17.833 |
| CD18/CD11b | Control | 12 | 0.426 | 0.340 | 0.270 | 0.524 | 0.071 | 0.992 |
| CD18/CD11b | Endometriosis | 12 | 0.171 | 0.184 | 0.135 | 0.247 | 0.000 | 0.583 |
| CD81/CD11b | Control | 12 | 1.627 | 0.883 | 1.556 | 1.506 | 0.478 | 3.041 |
| CD81/CD11b | Endometriosis | 12 | 0.947 | 0.555 | 1.014 | 0.762 | 0.217 | 2.156 |
| CD18/CD81/CD11b | Control | 12 | 0.727 | 0.550 | 0.568 | 0.340 | 0.000 | 1.828 |
| CD18/CD81/CD11b | Endometriosis | 12 | 0.508 | 0.416 | 0.350 | 0.510 | 0.000 | 1.407 |

Each row describes biological samples. The fluorescence-class labels reproduce the exported categories; they do not denote totals obtained by adding every category containing a given marker. Technical replicates and particles are not separate statistical observations.

### Table S1c Descriptive statistics on CD9 capture

Values are percentages in the seven exported fluorescence classes, which sum to 100% within each sample and capture. Single-, double- and triple-positive refer to the three fluorescent detectors (CD18, CD81 and CD11b); capture is specified separately. SD is the sample standard deviation ($n-1$ divisor). IQR is Q3−Q1, using R default quantiles.

| Fluorescence class | Group | n | Mean | SD | Median | IQR | Minimum | Maximum |
| --- | --- | --- | --- | --- | --- | --- | --- | --- |
| CD18 | Control | 12 | 1.694 | 2.227 | 0.812 | 1.158 | 0.179 | 7.889 |
| CD18 | Endometriosis | 12 | 1.421 | 2.225 | 0.611 | 0.776 | 0.085 | 8.110 |
| CD81 | Control | 12 | 90.131 | 15.583 | 96.150 | 3.367 | 44.563 | 98.188 |
| CD81 | Endometriosis | 12 | 95.021 | 4.706 | 96.528 | 1.753 | 81.685 | 98.898 |
| CD11b | Control | 12 | 5.454 | 12.240 | 0.546 | 1.623 | 0.179 | 42.004 |
| CD11b | Endometriosis | 12 | 0.429 | 0.315 | 0.353 | 0.224 | 0.100 | 1.187 |
| CD18/CD81 | Control | 12 | 1.282 | 0.737 | 0.992 | 0.573 | 0.503 | 2.869 |
| CD18/CD81 | Endometriosis | 12 | 2.251 | 2.275 | 1.493 | 1.366 | 0.359 | 8.423 |
| CD18/CD11b | Control | 12 | 0.230 | 0.470 | 0.097 | 0.104 | 0.000 | 1.706 |
| CD18/CD11b | Endometriosis | 12 | 0.082 | 0.130 | 0.040 | 0.039 | 0.000 | 0.465 |
| CD81/CD11b | Control | 12 | 1.062 | 0.762 | 0.810 | 1.033 | 0.269 | 2.559 |
| CD81/CD11b | Endometriosis | 12 | 0.632 | 0.403 | 0.494 | 0.265 | 0.252 | 1.632 |
| CD18/CD81/CD11b | Control | 12 | 0.147 | 0.132 | 0.119 | 0.073 | 0.000 | 0.426 |
| CD18/CD81/CD11b | Endometriosis | 12 | 0.164 | 0.136 | 0.121 | 0.169 | 0.000 | 0.406 |

Each row describes biological samples. The fluorescence-class labels reproduce the exported categories; they do not denote totals obtained by adding every category containing a given marker. Technical replicates and particles are not separate statistical observations.

#### Table S1d Descriptive statistics on CD81 capture

Values are percentages in the seven exported fluorescence classes, which sum to 100% within each sample and capture. Single-, double- and triple-positive refer to the three fluorescent detectors (CD18, CD81 and CD11b); capture is specified separately. SD is the sample standard deviation ($n-1$ divisor). IQR is Q3−Q1, using R default quantiles.

| Fluorescence class | Group | n | Mean | SD | Median | IQR | Minimum | Maximum |
| --- | --- | --- | --- | --- | --- | --- | --- | --- |
| CD18 | Control | 12 | 4.897 | 4.518 | 3.507 | 5.603 | 0.094 | 14.150 |
| CD18 | Endometriosis | 12 | 3.552 | 3.394 | 2.501 | 1.220 | 1.076 | 13.159 |
| CD81 | Control | 12 | 85.843 | 11.363 | 89.293 | 21.556 | 68.529 | 97.842 |
| CD81 | Endometriosis | 12 | 90.893 | 6.132 | 93.050 | 3.985 | 74.910 | 97.268 |
| CD11b | Control | 12 | 4.446 | 6.697 | 0.631 | 6.318 | 0.154 | 19.683 |
| CD11b | Endometriosis | 12 | 1.451 | 2.842 | 0.700 | 0.489 | 0.170 | 10.429 |
| CD18/CD81 | Control | 12 | 2.811 | 2.344 | 1.954 | 1.743 | 0.375 | 9.341 |
| CD18/CD81 | Endometriosis | 12 | 2.703 | 2.424 | 2.107 | 1.116 | 0.000 | 9.123 |
| CD18/CD11b | Control | 12 | 0.396 | 0.292 | 0.358 | 0.428 | 0.000 | 0.905 |
| CD18/CD11b | Endometriosis | 12 | 0.236 | 0.229 | 0.182 | 0.172 | 0.000 | 0.888 |
| CD81/CD11b | Control | 12 | 1.290 | 1.212 | 0.670 | 0.909 | 0.417 | 3.780 |
| CD81/CD11b | Endometriosis | 12 | 0.848 | 0.461 | 0.804 | 0.479 | 0.357 | 1.987 |
| CD18/CD81/CD11b | Control | 12 | 0.316 | 0.285 | 0.230 | 0.321 | 0.000 | 0.931 |
| CD18/CD81/CD11b | Endometriosis | 12 | 0.319 | 0.209 | 0.284 | 0.313 | 0.098 | 0.734 |

Each row describes biological samples. The fluorescence-class labels reproduce the exported categories; they do not denote totals obtained by adding every category containing a given marker. Technical replicates and particles are not separate statistical observations.

### Table S2a Complete feature comparisons on CD41a and CD63 capture

All effects are endometriosis minus control; each feature has 12 observations per group. Δ is the mean difference in percentage points. CI is the pointwise 95% percentile bootstrap interval from 2,000 unstratified resamples of the pooled sample-level records. g is Hedges’ g; δ is Cliff’s δ. All tests are two-sided.

| Capture | Fluorescence class | Δ [95% CI] | g | δ | Welch p | Wilcoxon p | Permutation p |
| --- | --- | --- | --- | --- | --- | --- | --- |
| CD41a | CD18 | 6.652 [1.380, 12.284] | 0.901 | 0.431 | 0.0376 | 0.0783 | 0.0347 |
| CD41a | CD81 | -8.060 [-25.375, 9.336] | -0.354 | -0.181 | 0.3787 | 0.4705 | 0.3774 |
| CD41a | CD11b | -1.982 [-16.539, 11.265] | -0.113 | -0.083 | 0.7774 | 0.7508 | 0.7751 |
| CD41a | CD18/CD81 | 2.987 [-3.625, 8.688] | 0.371 | 0.299 | 0.3572 | 0.2252 | 0.3695 |
| CD41a | CD18/CD11b | 0.997 [-0.495, 3.491] | 0.356 | 0.076 | 0.3841 | 0.7711 | 0.5887 |
| CD41a | CD81/CD11b | -1.129 [-2.939, 0.520] | -0.504 | -0.299 | 0.2162 | 0.2252 | 0.2103 |
| CD41a | CD18/CD81/CD11b | 0.536 [-0.880, 1.787] | 0.313 | 0.083 | 0.4360 | 0.7443 | 0.4331 |
| CD63 | CD18 | -1.482 [-5.147, 1.637] | -0.325 | -0.278 | 0.4201 | 0.2602 | 0.4803 |
| CD63 | CD81 | 6.555 [-2.106, 16.106] | 0.544 | 0.347 | 0.1844 | 0.1572 | 0.1911 |
| CD63 | CD11b | -6.038 [-11.636, -1.251] | -0.887 | -0.417 | 0.0453 | 0.0885 | 0.0183 |
| CD63 | CD18/CD81 | 2.119 [-0.632, 5.082] | 0.555 | 0.250 | 0.1774 | 0.3123 | 0.1772 |
| CD63 | CD18/CD11b | -0.255 [-0.479, -0.042] | -0.900 | -0.486 | 0.0356 | 0.0459 | 0.0328 |
| CD63 | CD81/CD11b | -0.680 [-1.256, -0.092] | -0.890 | -0.458 | 0.0362 | 0.0606 | 0.0338 |
| CD63 | CD18/CD81/CD11b | -0.219 [-0.623, 0.160] | -0.434 | -0.271 | 0.2841 | 0.2726 | 0.2827 |

Welch is the primary contrast. Wilcoxon uses the normal approximation with continuity correction. The permutation statistic is the unstudentized mean difference, with 10,000 unrestricted label shuffles and $p = (b+1)/10,001$. Bootstrap and permutation procedures used random seed 123 in the supplied analysis.

All p-values are nominal and come from an exploratory pilot study on a small number of samples. Student’s equal-variance t-test was not part of the reported analysis.

### Table S2b Complete feature comparisons on CD9 and CD81 capture

All effects are endometriosis minus control; each feature has 12 observations per group. Δ is the mean difference in percentage points. CI is the pointwise 95% percentile bootstrap interval from 2,000 unstratified resamples of the pooled sample-level records. g is Hedges’ g; δ is Cliff’s δ. All tests are two-sided.

| Capture | Fluorescence class | Δ [95% CI] | g | δ | Welch p | Wilcoxon p | Permutation p |
| --- | --- | --- | --- | --- | --- | --- | --- |
| CD9 | CD18 | -0.273 [-1.978, 1.475] | -0.118 | -0.097 | 0.7668 | 0.7075 | 0.7472 |
| CD9 | CD81 | 4.889 [-2.240, 14.730] | 0.410 | 0.167 | 0.3171 | 0.5067 | 0.3592 |
| CD9 | CD11b | -5.026 [-12.778, -0.128] | -0.561 | -0.361 | 0.1827 | 0.1410 | 0.0651 |
| CD9 | CD18/CD81 | 0.969 [-0.170, 2.566] | 0.553 | 0.292 | 0.1832 | 0.2366 | 0.1859 |
| CD9 | CD18/CD11b | -0.148 [-0.454, 0.059] | -0.414 | -0.403 | 0.3132 | 0.0996 | 0.3923 |
| CD9 | CD81/CD11b | -0.429 [-0.933, 0.038] | -0.681 | -0.333 | 0.1027 | 0.1749 | 0.1008 |
| CD9 | CD18/CD81/CD11b | 0.017 [-0.083, 0.119] | 0.125 | 0.090 | 0.7544 | 0.7290 | 0.7537 |
| CD81 | CD18 | -1.346 [-4.663, 1.786] | -0.325 | -0.083 | 0.4190 | 0.7508 | 0.4157 |
| CD81 | CD81 | 5.049 [-1.811, 12.142] | 0.534 | 0.097 | 0.1934 | 0.7075 | 0.1952 |
| CD81 | CD11b | -2.996 [-7.320, 0.792] | -0.562 | -0.028 | 0.1745 | 0.9310 | 0.1487 |
| CD81 | CD18/CD81 | -0.109 [-2.004, 1.750] | -0.044 | -0.042 | 0.9121 | 0.8852 | 0.9102 |
| CD81 | CD18/CD11b | -0.160 [-0.357, 0.049] | -0.589 | -0.354 | 0.1501 | 0.1488 | 0.1562 |
| CD81 | CD81/CD11b | -0.442 [-1.214, 0.203] | -0.465 | -0.125 | 0.2574 | 0.6236 | 0.2801 |
| CD81 | CD18/CD81/CD11b | 0.002 [-0.202, 0.197] | 0.009 | 0.097 | 0.9810 | 0.7074 | 0.9842 |

Welch is the primary contrast. Wilcoxon uses the normal approximation with continuity correction. The permutation statistic is the unstudentized mean difference, with 10,000 unrestricted label shuffles and $p = (b+1)/10,001$. Bootstrap and permutation procedures used random seed 123 in the supplied analysis.

All p-values are nominal and come from an exploratory pilot study on a small number of samples. Student’s equal-variance t-test was not part of the reported analysis.

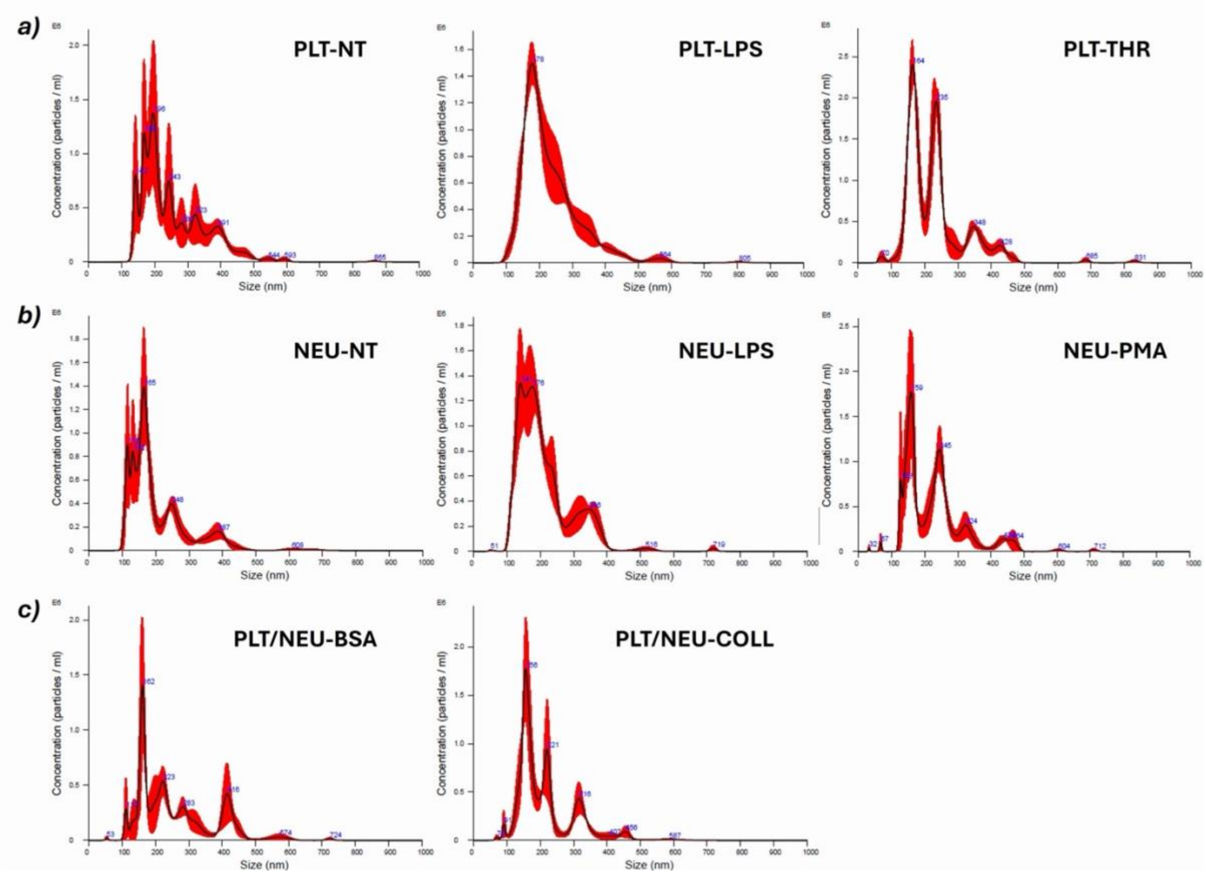


**Supplementary Figure S1.** Nanoparticle tracking analysis (NTA) measurements of: a) platelet-derived EVs (PLT) under different stimuli: non treated (NT), lipopolysaccharide (LPS), and thrombin (THR); b) neutrophil-derived EVs (NEU) under different stimuli: non treated (NT), LPS, and phorbol 12-myristate 13-acetate (PMA); c) platelet-neutrophil cocultures-derived EVs (PLT/NEU) under different stimuli: bovine serum albumin as control (BSA) and collagen (COLL). All samples were diluted 1:100 in 0,2um filtered PBS; three videos of 60s each were registered and averaged.

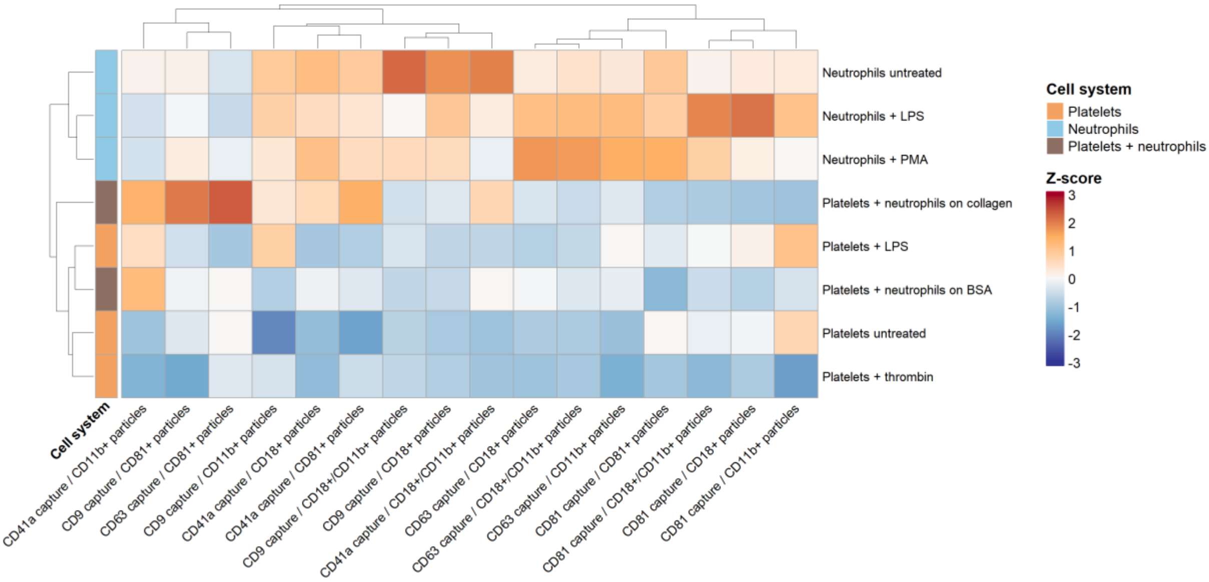


**Supplementary Figure S2. In vitro EV fingerprint heatmap.** Heatmap of selected in vitro EV features across platelet, neutrophil and platelet-neutrophil conditions. Neutrophil-derived conditions clustered with higher CD63/CD18 and CD63/CD11b signals, while co-cultures showed an intermediate platelet-neutrophil EV fingerprint.
